# Ancient Squirrel Coprolites Reveal Timing and Evolution of North American Mammoths

**DOI:** 10.64898/2026.12.10.772894

**Authors:** Sina Baleka, Tyler J. Murchie, Scott L. Cocker, Nicola A. Vogel, Libby Natola, McIntyre A. Barrera, Danielle M. Grant, Evan Morien, Sebastian Duchene, Chris Widga, Grant D. Zazula, Duane G. Froese, Hendrik N. Poinar

## Abstract

The origins and biogeography of Pleistocene mammoth populations in North America have been obscured by sparse deep-time genetic records. We analyzed permafrost-preserved ground squirrel coprolites from Yukon, Canada (spanning ∼17–700 ka), a concentrated source of ancient environmental DNA, which yielded mammoth mitochondrial DNA with mixed haplogroups and high local diversity. We report the first evidence of Clade F mammoths—typically associated with temperate Columbian mammoths—in high-latitude Beringia, as well as the earliest stratigraphically anchored genetic evidence for steppe-like mammoths in the New World (Mammuthus trogontherii-like), constrained by the Gold Run tephra (∼700 ka). These tightly constrained molecular fossils recalibrate the mammoth molecular clock using an independent geological chronometer, revealing a complex, multi-wave population history across the Arctic during the Early and Middle Pleistocene.

## Main Text

The dispersal of mammoths (*Mammuthus*) from Eurasia into North America represents one of the most significant megafaunal transitions of the Cenozoic. However, key uncertainties remain regarding both the timing of mammoth dispersal into North America and the taxonomic identity of the earliest colonizing populations. Morphological interpretations, based on dental records, initially suggested possible ancestry from the Middle Pleistocene Eurasian Southern mammoth (*M. meridionalis;* 1, 2), whereas more recent work points to the arrival of a more derived, steppe-like mammoth (i.e. *M. trogontherii*) population from northeastern Siberia (e.g. the Krestovka lineage) – around ∼1.2–1.4 Ma (*3–6*).

In Siberia, newly recovered mammoth mitogenomes from the Early and Middle Pleistocene suggest a complex pattern of diversification (*7*), while the oldest genetic evidence from North America is associated with a late–Middle Pleistocene woolly mammoth (*M. primigenius*) dated to ∼216 ka. This sequence falls near the base of a major mammoth mitochondrial lineage (Clade 3) and provides the earliest direct molecular evidence of woolly mammoths on the continent. Columbian mammoths (*M. columbi*) however, were present in North America well before this time, implying a substantial temporal gap between the initial entry and dispersal inferred from the fossil record and the oldest available genetic data. The absence of genetic information from securely dated Middle Pleistocene North American mammoths means that both the timing and identity of the earliest colonizing lineages remain unresolved, leaving current models heavily reliant on Siberian fossil chronologies that lack independent dating and thus rely on molecular clock assumptions that have not been validated in North America.

### Coprolites as Unexpected Archives of Deep-Time Ancient DNA

Resolving early mammoth dispersal into North America has been limited by the absence of securely dated Middle Pleistocene genetic material from the continent. While several deep-time mitogenomes have recently been recovered from Siberia, comparable North American sequences with independent chronological control remain extremely rare. Even in eastern Beringia (Alaska and Yukon), which preserves some of the most exceptional Quaternary fossil assemblages, chronologically-constrained fossil and genetic records are strongly biased toward the late Quaternary—particularly the last ∼100,000 years (*8*, *9*)—reflecting higher sampling density and generally better preservation. Consequently, genetic insights into earlier phases of mammoth evolution and dispersal rely on a small and geographically uneven set of deep-time sequences, constraining our ability to directly test hypotheses about early dispersal events and population structure of mammoths and their appearance in North America. Dating older material further complicates this picture, as specimens beyond the radiocarbon limit (∼50 ka) often lack accurate independent ages. Although sedimentary ancient DNA (sedaDNA) has begun to help bridge this gap, there are limited deep time deposits and DNA recovery is constrained by low endogenous DNA yields, heavier DNA degradation, and tenuous temporal bounds. These limitations underscore the value of alternative molecular archives capable of preserving organismal DNA across extended timescales. Such an archive, if carefully authenticated and independently dated, would provide a powerful tool to constrain the timing and dispersal of key taxa into North America as well as carefully calibrate loose molecular clocks across diverse taxa.

To address these challenges, we report on the recovery of diverse mammalian DNA from the coprolites of ancient ground squirrels (*Urocitellus sp.*) which are found in perennially-frozen loess deposits (yedoma) in central Yukon that span the Late to Middle Pleistocene (∼17–700 ka) and are constrained chronologically through a combination of radiocarbon dating for younger material, a tephra-defined stratigraphic context, and the Matuyama–Brunhes geomagnetic reversal (*10*); Fig. 1). These deposits provide much needed and rare access to deep-time material with robust temporal constraints, helping bridge the substantial chronological gap between radiocarbon-dated Late Pleistocene remains and the sparsely dated fossil record beyond its limit. We recently reported on the paleoecological signal recovered from these coprolites, with extensive discussions on wet lab and bioinformatic controls used to reconstruct and authenticate the diverse ancient environmental DNA content (*11*). These coprolites are preserved in middens—nesting and food storage structures with latrines — that represent spatially concentrated, biologically-derived deposits with minimal post-depositional disturbance and little to no evidence of leaching from surrounding sediments (*11–13*). Advances in ancient environmental DNA (aeDNA) methods allow for metagenomic classification from multiple species simultaneously (e.g. (*14*)). Our analyses reveal a rich spectrum of ancient DNA with a dominant faunal genetic signal unsurprisingly derived from ground squirrels (*Urocitellus* sp.). However, we also recover diverse mammalian DNA, including woolly mammoth (*Mammuthus primigenius*), steppe bison (*Bison* sp.), caballine horse (*Equus caballus*), caribou (*Rangifer tarandus*), thinhorn sheep (*Ovis* sp.), and northern collared lemming (*Dicrostonyx groenlandicus*). Our recently published data emphasize that these coprolites archive DNA from the broad mammoth-steppe guild (Fig. 2; (*15*, *16*). Plant ancient DNA recovered from the coprolites is dominated by taxa characteristic of mammoth-steppe vegetation, including graminoids and forbs such as wormwood/sagebrush (*Artemisia)*, plantain (*Plantago)*, dandelion (*Taraxacum)*, buttercups (*Ranunculus)*, grasses (*Poeae*), sedges (*Carex*), and willow (*Salix*). These data align with local and regional reconstructions of the mammoth-steppe ecosystem as derived from sedaDNA, pollen, plant macrofossils, insect, and macro remains like bones and teeth (*9*, *14*, *17–20*). Assessments of DNA damage and ecological communities are consistent with these sequences being ancient and temporally coherent, as observed across the entire metagenomic dataset (Fig. 2).

**Fig. 1.**
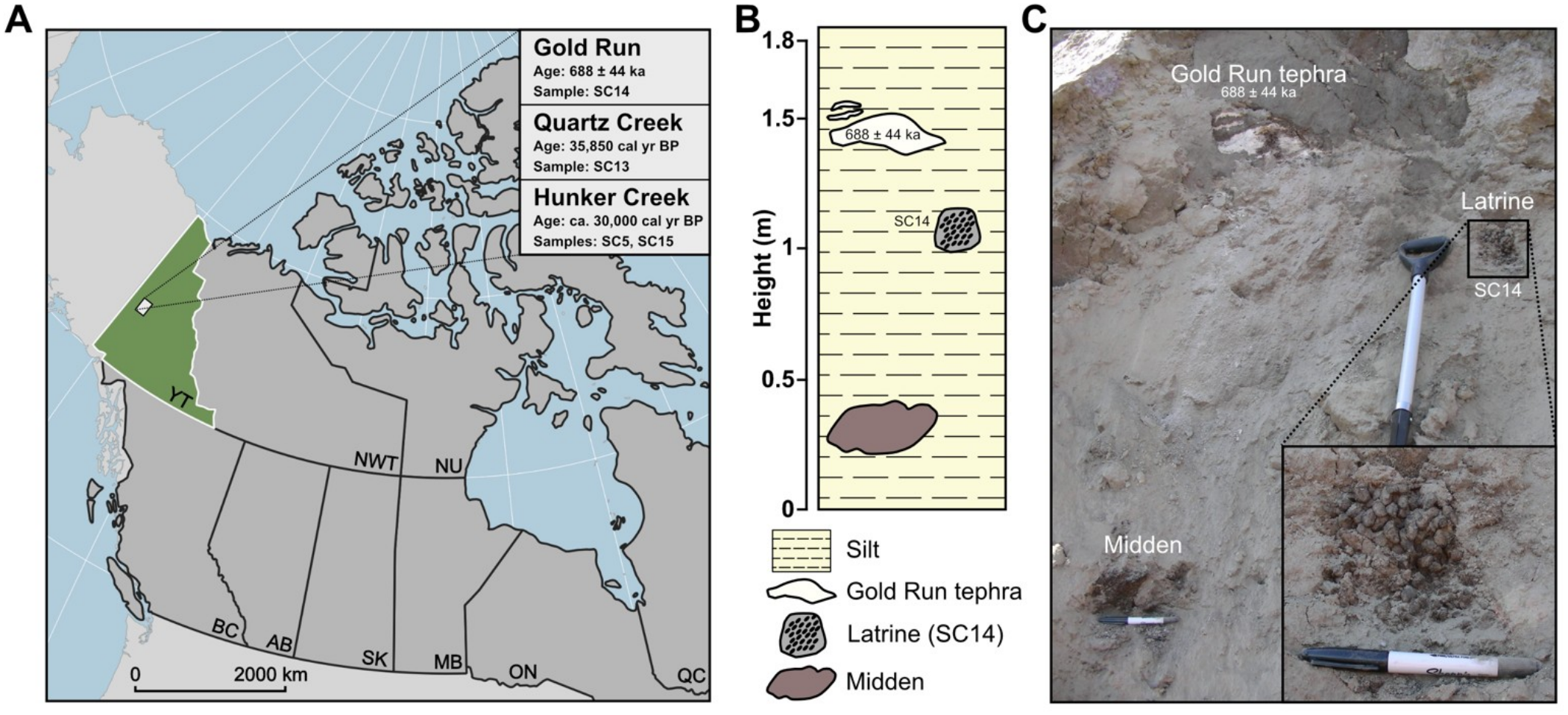
Stratigraphic and geographic context of Yukon coprolite sites and the Gold Run tephra. (A) Location of the Klondike goldfields in northwestern Canada with the Gold Run (688 ± 44 ka; sample SC14), Quartz Creek (35,850 cal yr BP; sample SC13), and Hunker Creek (ca. 30,000 cal yr BP; samples SC5 and SC15) sites. (B) Stratigraphic profile of the Gold Run site showing the Gold Run tephra (688 ± 44 ka), ground squirrel midden, and latrine (SC14). (C) Photograph of the Gold Run site stratigraphy with an inset of the latrine.

**Fig. 2.**
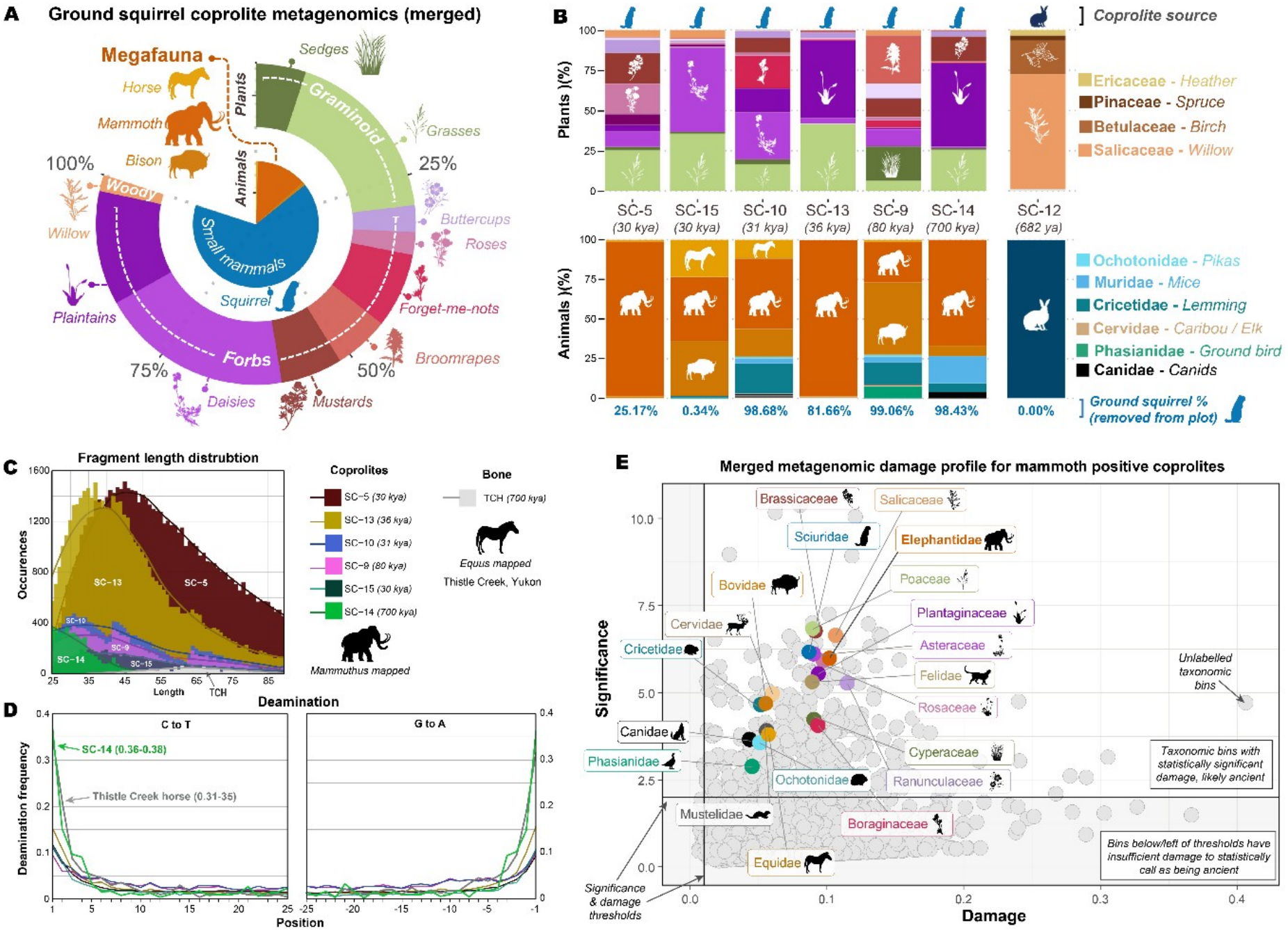
Authenticity of ground squirrel derived mammoth-steppe aDNA. (**A**) Merged metagenomic profile of top 10 animal and plant families. (**B**) Stacked bar plots of individual coprolite libraries from **A**. (**C**) Overlaid fragment length distributions of mammoth and horse mapped libraries. (**D**). *mapDamage* deamination frequencies of libraries from **C**. (**E**) *metaDMG* profile of the total metagenomic signal from mammoth positive coprolites with emphasis on taxa from **A**/**B**.

Here, we focus on the genomic signal pertinent to mammoths (*Mammuthus*). Of the 14 coprolites yielding sufficient DNA, six contained reads mapping to the mammoth mitochondrial genome, including, in several cases, contemporaneous mixtures of mitochondrial clades. The oldest coprolite sample (SC14) was recovered ∼40 cm below the early-Middle Pleistocene Gold Run tephra, which has been independently dated using multiple methods to about 700 ka with associated errors (*21–23*). The Gold Run tephra is associated with ancient relict permafrost at the reference site (*23*) and Middle Pleistocene small mammals (*24*). The tephra has a recent U-Pb age on associated zircons of 688 ± 44 ka ((*22*); Fig. 1), consistent with the bounding normal magnetic polarity of the host sediments (*21*, *23*) indicating an early Brunhes Chron (<780 ka). The Gold Run tephra was previously used in the landmark paleogenomic study of Orlando et al. (2013) to push back the origins of *Equus* (*25*). Our data represent the oldest independently-dated mammoth DNA recovered from North America, providing direct constraints on their evolution and timing in the Americas.

### Mammoth Evolutionary History in Late Pleistocene Beringia

Following detection of mammoth DNA using the PalaeoChip Arctic 1.0 bait set (*26*), we re-enriched using a proboscidean-specific mitochondrial genome bait set. This allowed us to reconstruct complete or partial mitochondrial genomes from six of the 14 ground squirrel coprolites analyzed, spanning an age range from ∼30 ka to ∼700 ka. Despite the limited sample size, these mitogenomes capture almost all known North American mammoth mitochondrial diversity, including haplogroups C, DE, and F, as well as the first North American evidence for a haplotype related to the *Mammuthus trogontherii*-like lineage associated with the Krestovka and Adycha specimens (Fig. 3; (*5*). The only American lineage not represented is the recently described haplogroup G, identified in Mexican Columbian mammoths only (20).

**Figure 3:**
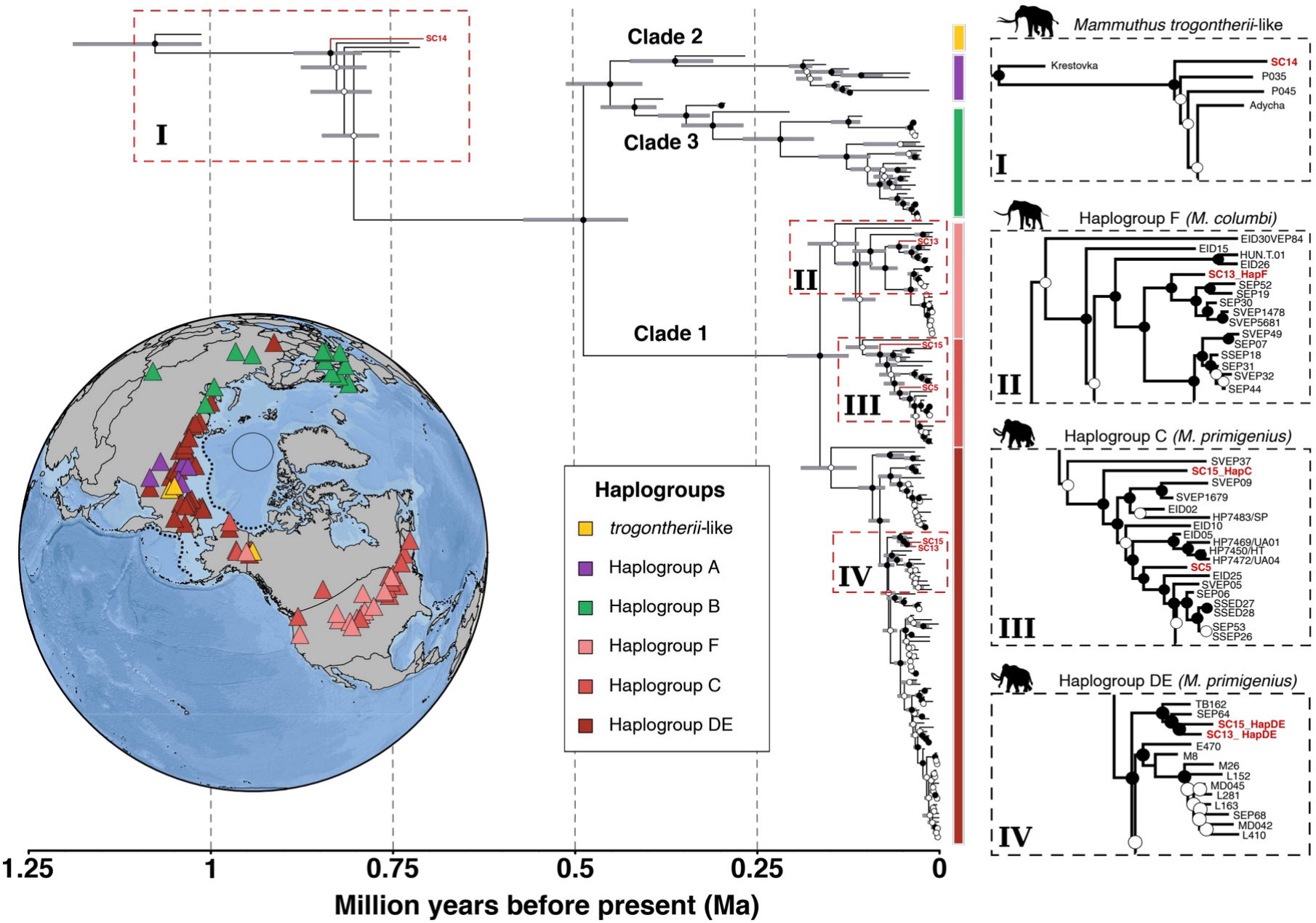
Maximum clade credibility tree of Middle and Late Pleistocene *Mammuthus* mitogenomes, including newly generated sequences (red labels). Node support values are indicated by colored circles, with black denoting posterior support ≥0.9 and white <0.9. Major mitochondrial haplogroups (A–F) and principal clades are labeled and color-coded according to haplogroup assignment as follows: *trogontherii*-like (yellow), Haplogroup A (purple), Haplogroup B (green), Haplogroup F (pink), Haplogroup C (red), and Haplogroup DE (dark red). Colored bars adjacent to the tree indicate haplogroup membership across the phylogeny. Magnified clade insets highlight key portions of the tree, including the *trogontherii*-like lineage and the principal *Mammuthus* haplogroups (F, C, and DE). The globe inset illustrates the geographic distribution of samples, with symbol colors corresponding to haplogroup assignment using the same color scheme. The x-axis shows time in millions of years before present (Ma).

Three of our samples, which date between ∼30 and 36 ka, contained mixtures of two distinct mammoth mitochondrial haplotypes, coinciding with the emergence of the Bering land bridge at ∼36 ka (*28–30*). Together, these data reveal high mitochondrial diversity in a small temporal window and demonstrate that multiple mammoth clades co-occurred locally as was also noted with Mastodons (*31*). Two of these mixed samples comprise haplogroups C and DE—lineages associated with Late Pleistocene North American woolly mammoths—while a third sample dated to ∼35.8 ka contains a mixture of haplogroups DE and F (Fig. 3; SOM). Haplogroup F is associated with morphologically identified Columbian mammoths, which are typical of the North American mid-continent warm open grasslands. Its presence in high-latitude Yukon is unexpected (*32*). There are three potential explanations: (i) the sequence derives from an early woolly mammoth relict population carrying haplogroup F, (ii) Columbian mammoths migrated farther north than previously recognized, or (iii) ongoing hybridization between woolly and Columbian mammoths transferred haplogroup F back into woolly mammoth populations, although this direction of gene flow has not yet been seen in mammoth genomic data. Given that the recovered sequence is nested within haplogroup F rather than basal, the data appear to be most consistent with either scenario (ii) or (iii).

### Well-Constrained *Trogontherii-*like Mitogenome Refines Mid-Pleistocene Timelines

Previous studies of deep-time mammoth mitogenomes have demonstrated that Late Pleistocene Columbian mammoths have a hybrid origin, with ∼40% of their ancestry derived from deep lineages once situates in Siberia, currently identified as the Krestovka lineage, and ∼60% from the woolly mammoth lineage (*5*, *33*). This admixture appears to have occurred at least twice. There was an initial Middle Pleistocene event ∼420 ka (95% HPD 800-125 ka; (*6*) between a steppe mammoth and an ancestral population of early woolly mammoths which contributed ∼50% of its genetics to the Columbian mammoth genome. This was followed by a Late Pleistocene introgression (∼30 ka) between woolly and Columbian mammoths contributing an additional ∼11-13% (5). Despite these genomically inferred dates, the timing of the initial immigration of *trogontherii*-like mammoths into North America—and the subsequent hybridization events—remains poorly resolved.

We recovered a nearly complete (∼90%) mitochondrial genome at 5.7-36.9X coverage (SOM) from specimen SC14, which is securely constrained between the Gold Run tephra and the Matuyama–Brunhes polarity reversal (26–28; Fig. 1). This age of ∼700 ka is consistent with the early *Equus* genome of Orlando et al. (*25*) and recovered small mammal assemblages associated with the Middle Pleistocene Gold Run tephra (*24*). Independently constrained Middle Pleistocene sequences remain rare, yet are essential for calibrating evolutionary timelines and testing molecular dating frameworks that have historically relied on sparse and unevenly distributed data. Critically, our carefully reconstructed genome falls between the two Early Pleistocene Siberian lineages represented by the Krestovka and Adycha specimens, together with several recently recovered northeastern Siberian mitogenomes (Fig. 3). This represents the first genetic evidence of a *trogontherii*-like mammoth in the Americas and its phylogenetic placement supports the existence of a diverse *trogontherii*-like population in Beringia/northeastern Siberia with recent paleontological evidence raising the possibility of *M. trogontherii* in Alberta (*34*). Our findings are consistent with morphological hypotheses positing steppe mammoths as ancestral to the endemic North American Columbian mammoth as well as the Holarctic woolly mammoth (*4*). Additionally, we use this specimen as a temporal anchor to revisit the current molecular dating framework used in mammoth paleogenomics (e.g. 7).

Previous molecular dating efforts have largely depended on a combination of radiocarbon-dated tip calibrations and roughly estimated fossil priors on deep nodes to establish evolutionary timelines of mammoth populations well beyond the limit of radiocarbon dating (∼50 ka; e.g. 5, 7). While this approach has enabled broad reconstructions of mammoth evolutionary history, it is inherently sensitive to uncertain fossil ages on root priors (deep nodes) and limited temporal sampling. As many Early and Middle Pleistocene mammoth specimens lack precise chronological control, independent stratigraphic or radiometric constraints, it is difficult to evaluate the accuracy of inferred ages of tip dates as well as divergence times.

To directly assess the impact of these assumptions, we revisited the dating framework used by Chacón-Duque et al. (*7*), who combined radiocarbon-dated samples with a root prior on the split between mammoths, Asian elephants and African elephants (5.3 Ma; 30). Using the same sequence dataset and BEAST (*36*) model configuration as in Chacón-Duque et al., we added the stratigraphically constrained SC14 mitogenome and estimated its age using their single-sample tip-dating approach Under this framework, SC14 was inferred to be approximately 1 Ma old, exceeding its geological maximum age which is independently constrained to < 780 ka and > 688 ± 44 ka (see above). Examination of the posterior distributions (SOM) revealed that the data consistently favored a younger root age (mean 4.1 Ma; 95% HPD 3.4–4.9 Ma), with no overlap with the prior mean of 5.3 Ma. This indicates that the molecular signal was pulling the root age younger within the constraints of the imposed calibration. Further tests supported even younger root age estimates under less informative priors or when assuming younger root ages (SOM). Because a deeper root prior effectively constrains overall tree depth, it leads to slower inferred substitution rates, which in turn inflate the ages of internal nodes and undated tips. Our results underscore the importance of robust, independently constrained deep-time calibration points. In their absence, strongly parameterized root priors can dominate rate estimation, particularly in datasets with limited internal calibrations. Integrating securely dated Middle Pleistocene mitogenomes thereby strengthening molecular clock analyses and improving concordance between molecular and geological timelines.

Given the slow evolutionary rates in elephants, strict clocks are typically used in mitochondrial genome analyses. However, to ensure if that approach was supported, we evaluated clock model choice using generalized stepping-stone sampling and found stronger support for a relaxed molecular clock over a strict clock (SOM). We adopted a revised dating strategy using a relaxed clock, restricting the dataset to *Mammuthus* mitogenomes only, and relying exclusively on radiocarbon-dated tip calibrations except for the inclusion of SC14 with its geologically constrained age (median: 712 ka with an uncertainty of 68 ka) and without imposing a prior on the root age or including any outgroup elephant taxa (SOM). This approach yielded consistently younger age estimates than previous studies (Fig. 4 & SOM), with the largest discrepancies observed among Middle Pleistocene specimens. In contrast, dates closer to the radiocarbon-calibrated time range were less affected (Fig. 4), indicating, not surprisingly, that the influence of deep priors is strongest where independent temporal constraints remain weakest.

**Fig. 4.**
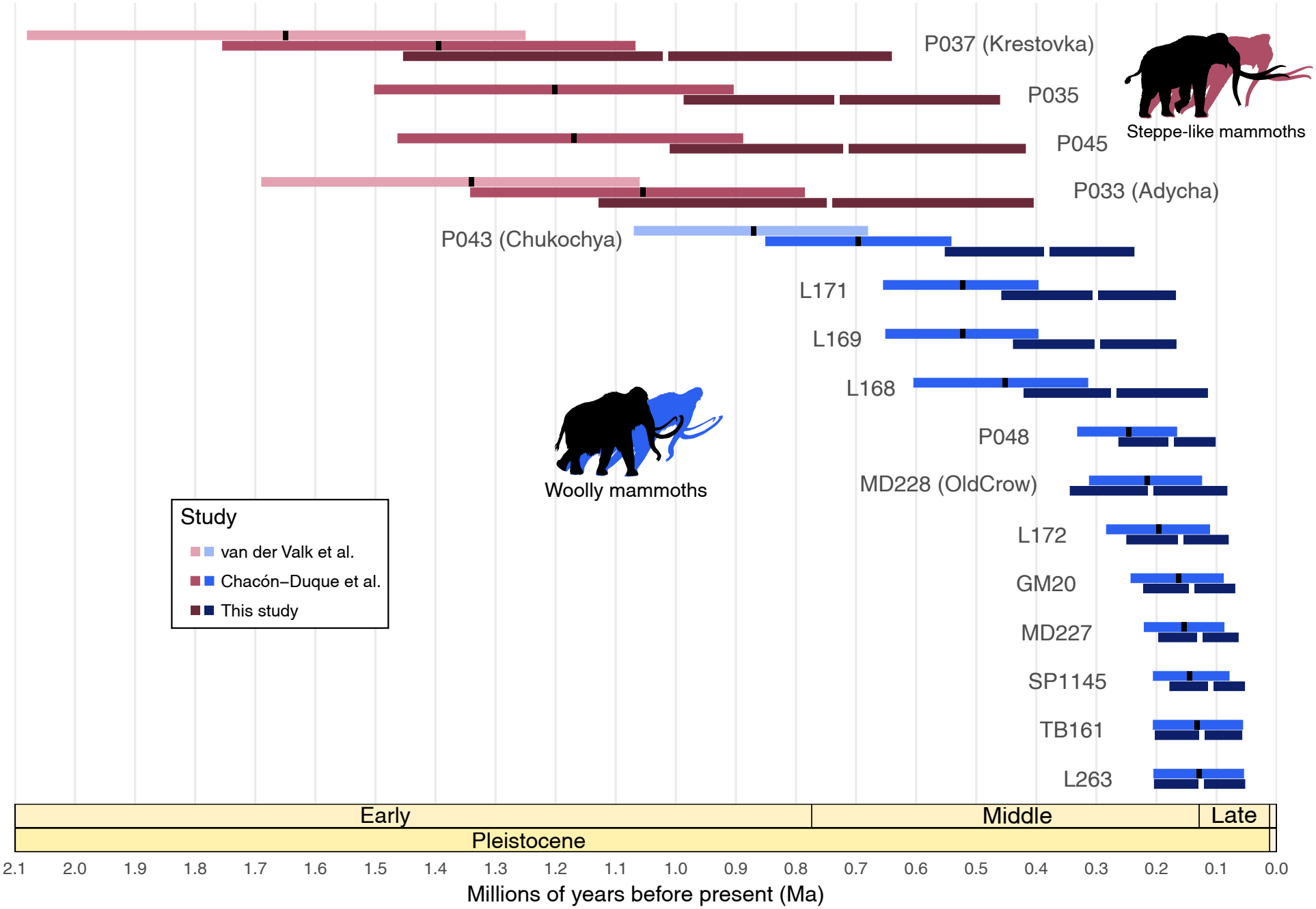
Comparison of molecular age estimates for deep-time mammoth mitogenomes across studies. Age estimates for 16 Early and Middle Pleistocene mammoth mitochondrial genomes inferred in this study are compared with those previously reported by van der Valk et al. (2021) and Chacón-Duque et al. (2025). Horizontal bars represent the 95% highest posterior density (HPD) intervals for each specimen, with the mean estimate indicated by a vertical marker (black or white for visibility depending on bar color). Steppe-like mammoths are shown in red and woolly mammoths in blue.

These new results refine both the timing and complexity of mammoth dispersals across the Northern Hemisphere (Fig. 5). The stratigraphic position and age of SC14 indicate that the *trogontherii-*like lineage was present in North America before ∼700 ka. Given the occurrence of Columbian mammoths in Florida at ∼1.3 Ma (*37*), this pattern is consistent with either an earlier initial dispersal followed by long-term persistence of relict *trogontherii*-like populations in the Yukon, or with multiple waves of immigration into North America during the Early and Middle Pleistocene. Our revised age estimate for the Chukochya mitogenome—the earliest currently available woolly mammoth mitochondrial genome—also has important implications. We obtain a substantially younger mean age of ∼383 ka (95% HPD: 236–552 ka; Fig. 4 & SOM), compared to previous estimates approaching ∼700 ka (*7*). While this does not imply a later origin for woolly mammoths, it simply refines the minimum age currently supported by mitochondrial DNA data. Importantly, it also decreases the maximum age for a potential hybridization event between woolly and *trogontherii*-like mammoths that gave rise to Late Pleistocene Columbian mammoths. As discussed by Lister and Dalén (*6*), the previously inferred age of Chukochya (with an upper bound near 800 ka) was used to argue that hybridization must be younger than the estimate of it’s age, given that the *primigenius*-like component of the Columbian mammoth genome falls within the diversity of Chukochya. Under our revised chronology, the temporal window for such introgression is correspondingly younger than ∼550 ka. In contrast, our age estimate for the Old Crow mitogenome (MD228), the oldest North American woolly mammoth mitogenome, remains largely unchanged (Fig. 4; SOM; Table S1), continuing to support a pre-200 ka arrival of woolly mammoths into North America (*38*).

**Fig. 5.**
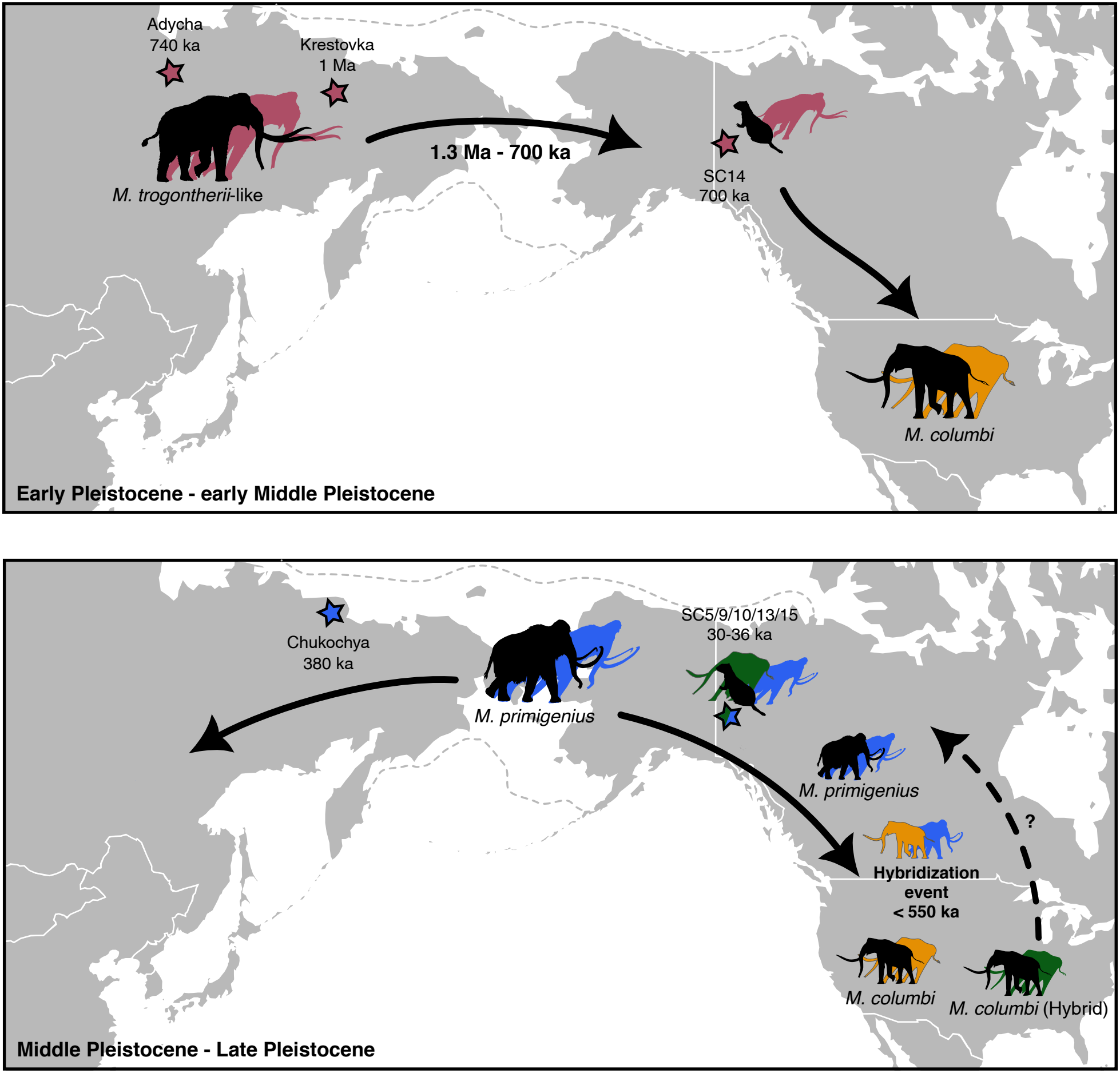
Dispersal and hybridization history of mammoths in North America. **Top panel (Early–early Middle Pleistocene):** *Mammuthus trogontherii*-like mammoths dispersed from Eurasia into North America before ∼700 ka, as indicated by the age of the SC14 specimen recovered from a Yukon ground squirrel latrine. Earlier Eurasian representatives include Adycha (∼740 ka) and Krestovka (∼1 Ma). Following their arrival, these mammoths spread southward and gave rise to the Columbian mammoth (*M. columbi*). The oldest known *M. columbi* fossil, from Florida (∼1.2 Ma), suggests an earlier presence of this lineage in southern North America, raising the possibility that the SC14 mammoth from Yukon represents either a relict northern population or a later dispersal into the region. **Bottom panel (Middle–Late Pleistocene):** Woolly mammoths (*M. primigenius*) evolved in Beringia, with the oldest known specimen from Chukochya dated here to ∼380 ka. Woolly mammoths dispersed into North America before ∼200 ka and hybridized with resident Columbian mammoths, producing the hybrid Columbian lineage. Late Pleistocene Yukon ground squirrel coprolites (SC5, SC9, SC10, SC13 and SC15; ∼30–36 ka) contain both woolly mammoths and the hybrid Columbian form, indicating continued coexistence of these lineages in eastern Beringia. The dashed arrow indicates a likely northward dispersal of the hybrid Columbian lineage, consistent with its presence in specimen SC13. Colors indicate mammoth lineages: red, *M. trogontherii*-like; blue, *M. primigenius*; yellow, *M. columbi*; green, hybrid *M. columbi*. Arrows indicate inferred dispersal events and stars denote sample localities.

These results highlight the power of stratigraphically anchored deep-time sequences within molecular clock analyses to refine evolutionary timelines. The independently constrained SC14 mitogenome provides an exceptionally valuable Middle Pleistocene calibration point that complements existing much younger radiocarbon-dated datasets enhancing temporal resolution across the mammoth phylogeny. By incorporating these well-dated sequences, molecular dating frameworks can more effectively capture the timing of lineage diversification and dispersal, enabling increasingly robust reconstructions of mammoth evolutionary history. Although our data are currently limited to mitochondrial genomes and thus cannot fully resolve species identities or directly detect hybridization events, they provide important new constraints on the temporal and geographic distribution of mammoth mitochondrial lineages.

Further, our revised chronology for the Chukochya lineage suggests that the molecular clock for mammoths may be faster than previously estimated when only deep fossil priors are used for calibration. Just as the Thistle Creek horse (*25*) improved our understanding of *Equus* evolution, the SC14 mitogenome provides a critical anchor to align the genetic and geological records of the mammoth lineage. These results demonstrate the potential of unconventional substrates, such as ground squirrel coprolites, to address deep-time evolutionary questions. By integrating stratigraphically anchored ancient DNA into molecular clock analyses, we can better constrain evolutionary timelines and build a more robust, geologically grounded history of the Pleistocene’s most iconic megafauna.

## Acknowledgments

Thank you to the Tr’ondëk Hwëch’in First Nation, First Nation of Na-Cho Nyäk Dun, and the placer gold mining community of the Klondike for their continued support of our research and access to study sites in central Yukon. We thank all former and current members of the McMaster Ancient DNA lab for continued input on the analyses and draft. Thanks to Brian Golding for providing access to his computing cluster at McMaster University. We thank Love Dalén for discussion around the data and input from previously unpublished data. Thanks to all members and affiliates of the Hakai Institute and Tula Foundation for their financial, facility, and computational support—with special thanks to Eric Peterson and Christina Munck. Thanks to the staff at the Farncombe Metagenomics Facility for their assistance with sequencing at McMaster University, and Rute Clemente-Carvalho along with Biodiversity Genomics support staff for sequencing at the Hakai Institute. We acknowledge the use of AI-assisted language tools (ChatGPT, OpenAI) to improve clarity and structure of portions of the manuscript text. All scientific analyses, interpretations, and conclusions were developed and verified by the authors.

## Funding

German Research Foundation grant BA 6767/1-1 (SB)

Investissement d’Avenir grant ANR-16-CONV-0005 (SD)

NSERC Alliance (HNP and TJM)

NSERC Discovery (HNP and DGF)

University of Alberta Northern Research Awards (SC)

Tula Foundation

Michael G. DeGroote Chair in Genetic Anthropology (HP)

## Author contributions

Conceptualization: SB, TJM, SLC, DGF, HNP

Methodology: SB, TJM, SLC, NAV, LN, MAB, DMG, EM, GDZ, DGF, SD

Investigation: SB, SD, NAV, TJM, LN, DMG, MAB

Visualization: SB, TJM, SLC, DMG, LN, NAV

Funding acquisition: DGF, HNP

Project administration: DGF, HNP

Supervision: DGF, HNP, SD

Writing – original draft: SB, DGF, TJM, HNP

Writing – review & editing: all authors

## Data and materials availability

All raw sequence data have been uploaded to the NCBI SRA (BioProject: PRJNA1180709) and made publicly available. The PalaeoChip Arctic v1.0 bait sequences used for capture enrichment are available via Zenodo (https://doi.org/10.5281/zenodo.5643845). Reconstructed mitochondrial genomes have been deposited in GenBank under accession numbers QB169540-QB169545.

## Supplementary Materials

Materials and Methods

Figs. S1 to S11

Table S1-S5

References (*39–107*)

