## Supplementary Materials for "Ancient Squirrel Coprolites Reveal Timing and Evolution of North American Mammoths"

Corresponding author: sina.baleka@gmail.com, duane@ualberta.ca, poinarh@mcmaster.ca


**The PDF file includes:**

Materials and Methods
Figs. S1 to S11
References (39-107)

### Materials

#### Field recovery

Sample collection was conducted under licenses issued through the Yukon Government Science and Explorers Act or by Yukon Government scientists (Grant Zazula, and Elizabeth Hall and Susan Hewitson) and with permission from the Tr’ondëk Hwëchin First Nation whose Traditional Territory includes our study region. Collection took place over field seasons from 2007 through 2021 in the Klondike goldfields of central Yukon Territory, Canada. Arctic ground squirrel material included both middens and isolated latrines. All samples were first transferred to freezers in Dawson City, then moved to storage facilities at the Yukon Paleontology Program in Whitehorse, and later to the Permafrost Archives Science Laboratory at the University of Alberta in Edmonton.

#### Chronology

In total, 14 coprolite samples were analyzed and dated using radiocarbon analyses and/or stratigraphic association with volcanic tephra. See Murchie et al. (*11*) for further details and data on aging. Seven samples were processed for radiocarbon dating (Table S3 of 11). Pretreatment was carried out at the University of Alberta using an acid-base-acid protocol. Samples were subsequently freeze-dried, sealed in sterilized vials, and sent either to the W. M. Keck Carbon Cycle Accelerator Mass Spectrometer Facility at the University of California Irvine (UCIAMS) or to the André E. Lalonde National Facility in Accelerator Mass Spectrometry at the University of Ottawa (UOC). CO2 production, graphitisation, and radiocarbon abundance measurements were completed at both facilities. Radiocarbon dates (14C) were calibrated using OxCal version 4.4 (*39*) and the IntCal20 radiocarbon calibration curve (*40*). The remaining six samples were assigned ages based on their association with tephra. Samples were prepared and geochemically analyzed at the University of Alberta on a JEOL 8900R electron microprobe by wavelength dispersive spectrometry using standard methodologies (*41*). Correlations to the Dawson, Sheep Creek-Klondike and Gold Run tephras were confirmed through concurrent analysis of known reference samples housed in the John Westgate Tephra Collection at the University of Alberta. See Table S3 and S4 in (*11*) for further details.

### Methods

#### Ancient DNA: general processing and facilities

Ancient DNA wet-lab procedures were performed in dedicated aDNA clean rooms at the McMaster Ancient DNA Centre (McMaster University) and the newly built Palaeogenomics Facility at the Hakai Institute (Quadra Island, BC). The McMaster Ancient DNA Centre is organized into dedicated facilities for sample preparation (with physical separation between laboratories for discrete tissues and environmental samples), mastermix solution setup, and DNA extraction through library preparation. The post-indexing clean room (used for capture enrichment) is physically isolated, and the subsequent high-copy PCR workspace is in an adjacent building. The centre follows a unidirectional workflow from low-copy to high-copy facilities to reduce the chance of cross-contamination. Each dedicated workspace is physically separated with air pressure gradients between rooms to reduce airborne contamination. Before each phase of laboratory work, dead air hoods and workspaces were cleaned with a solution of 6% sodium hypochlorite (commercial bleach) followed by a wash with Nanopure purified water (Barnstead) and 30 minutes of UV irradiation at >100 mJ/cm2.

The Hakai Institute Palaeogenomics Facility is likewise dedicated to aDNA research and physically separated from laboratory spaces containing modern DNA and post-PCR amplicons. The lab uses a positive-pressure HEPA filtration system in which the air is filtered every 60 seconds, maintains five zones of air-pressure gradients between internal rooms, includes dedicated rooms for clean-suit donning and decontamination, reagent preparation, subsampling, DNA extraction, and library preparation, uses multi-point ceiling UV-C irradiation for full-room sterilizations, and employs continuous facility-wide monitoring of $CO_2$, air-pressure gradients, and temperature (by room and across all refrigerated equipment). Equipment, tabletops, and work spaces are cleaned before and after use with either in-house preparations of 1.2% sodium hypochlorite (subsampling and decontamination rooms) or DNA Away (ready-to-use decontaminant containing sodium hydroxide and sodium hypochlorite) and ELIMINase (ready-to-use decontaminant containing sodium citrate dihydrate; reagent and extraction rooms (*42*, *43*). Bleach alternatives are used in rooms where guanidine salts are routinely handled to minimize the risk of accidental reactions that generate toxic gases (i.e. chloramine, chlorine, and hydrogen cyanide). Workstations and rooms are UV irradiated after each session and repeat-use plastic ware (tube racks) are rinsed with water, submerged in 1.2% sodium hypochlorite for >2 minutes, rinsed in Barnstead smart2pure water, and UV irradiated for 60 minutes. The Hakai Palaeogenomics Facility also follows a unidirectional workflow from low-copy to high-copy workspaces. The post-indexing and enrichment workstation, along with the modern environmental DNA cleanrooms and sequencing facility, are housed in a building physically separated from the aDNA lab.

#### DNA extraction

Here, we report on data from six coprolites where woolly mammoth mitochondrial genomes could be reassembled. For full details spanning extraction through bioinformatic processing for all samples, see (*11*).

Multiple studies have shown that aDNA can be heterogeneously distributed among discrete tissues and environmental deposits (*44–52*). Accordingly, we homogenized several available faecal pellets recovered from the same midden context to maximize aeDNA recovery at the midden level in cases where preservation in any single pellet was poor. Pellet subsampling was performed in the sedimentary DNA laboratory at the McMaster Ancient DNA Centre. The day prior to subsampling, metal tools were bleached (6% NaClO) thoroughly, rinsed with ultrapure water, then baked at ~200°C for 6 hours overnight and left to cool in the oven. The next day, work surfaces were wiped with bleach and then ultrapure water, and sample tubes/bags were removed from the freezer to thaw. For each sample, a sterile tin foil sheet was placed on the surface, which was wiped with bleach and rinsed with ultrapure water. Weigh boats and plastic/metal scoopulas were arranged in the work area, after which a mobile tabletop UV unit was placed above the work surface. The work area and tools were UV-C irradiated for ~20 minutes, with the tools flipped and the bench top UV moved after ~10 minutes to maximize coverage. Fresh bleach sterilized nitrile gloves were used for each sample. Faecal pellets were poured into a sterile weigh boat and the contextually associated pellets were manually homogenized with the metal tools. Subsamples of 0.2–0.1 g were transferred to PowerBead Pro tubes (Qiagen), and the remaining homogenized pellet material was poured into 50 mL tubes for long term cold storage (-20°C). The work area was thoroughly cleaned with bleach and rinsed with ultrapure water, and the same setup procedure was repeated for each sample again, including ~20 minutes of UV-C irradiation between samples to minimize airborne cross-sample contamination. Air blanks (empty PowerBead Pro tubes) remained open during all sediment-handling phases. Lids of these negative controls were closed during UV irradiation so that any airborne contamination captured in the blanks would be retained throughout processing. These air blanks (total = 6) became extraction negative controls to monitor for background contamination with each batch, which were carried through all subsequent processing steps.

Initial homogenized extracts (batch 1, see 11) used 0.2 grams of subsampled coprolite, processed with a disintegration phase including an overnight proteinase K digestion followed by silica spin-column purification with a high-volume guanidinium binding buffer (*26*, *53*). During subsequent tests (see 11) we found that a 0.1 gram input performed better because higher inputs caused overwhelming inhibitor co-elution. During disintegration/lysis, subsamples were loaded into PowerBead Pro tubes pre-loaded with 1 mL of a custom digestion buffer composed of: Tris-Cl 0.02 M, SDS 0.5%, CaCl2 0.01 M, PowerBead Solution 50%, DTT 100 mM, PTB 5 mM, PVP 2.5% (*26*, *54*). Samples were physically disrupted using a TissueLyser I for 10 minutes at 20/S. They were then centrifuged at 10,000 rcf for 1 minute to pellet the lysate, beads, and coprolite input, after which proteinase K (0.25 mg/mL) was individually added to each tube (12.5 μL). Tubes were finger-vortexed until the pellets were dislodged and both the beads and subsample could flow freely in the tube when inverted. Tubes were arranged in a vertically rotating incubator set to 37°C (~18 rpm) and ran overnight for ~20 hours. The next day, tubes were centrifuged at 10,000 rcf for 5 minutes. The supernatant was removed and transferred to fresh 1.5 mL tubes for immediate purification or frozen for later processing (depending on sub-batch size given centrifuge capacity limits).

For purification, high-volume binding buffer was prepared at 13 volumes per volume of lysis supernatant following Dabney et al. (*53*), containing: guanidinium HCL 5 g/mol, isopropanol 40%, sodium acetate 0.1 M, Tween-20 0.05%. The binding buffer was dispensed into individual 15/50 mL tubes and the ⪅ 1 mL of lysis supernatant was pipetted into the 13 mL of buffer, then mixed by repeated inversion. The tubes were then placed in a refrigerated centrifuge, with all buckets carefully balanced to within ~0.01 grams (by slowly squirting water into the bucket sleeve on a high-precision scale tared to the heaviest bucket), and centrifuged overnight (~18 hours) at 1500 rcf, and set to 4°C (*26*). The next day during setup, centrifuge speed was increased to 3500 rcf for ~1-2 hours while the work area was re-sterilized and the plasticware was labelled. Once removed, the 14 mL of supernatant was carefully poured into high-capacity silica column binding tubes from the Roche High Pure Viral Nucleic Acid Kit, taking care to not disrupt the inhibitor pellet that had formed at the base of the 15/50 mL tubes from the overnight cold spin. Purification proceeded as per (*53*) with two washes (710 mL of PE Buffer, Qiagen) to remove residual salts, a 1 minute dry spin (rotated 180° after 30 seconds to maximize ethanol removal), and the extracts were eluted in 25 μL of EBT twice for a total extract volume of 50 μL.

The supplementary materials of (*11*) describe our experimental efforts to optimize inhibition removal while retaining as much aDNA as possible. In that work, we tested 8 extraction variants. Several of the non-cold-spin variants were taken through sequencing here to maximize our mitogenomic re-assemblies.

#### Library adaptation

Double-stranded library preparation (dsLP). Most extracts were converted to libraries using dsLP (*55*, *56*). A subset from batch 4 (see 11) were prepared with the same protocol, but with Uracil-DNA glycosylase (UDG) treatment added to repair uracil miscoding lesions caused by hydrolytic deamination. Library negative controls were included in each batch.

Step 1, blunt end repair: non-UDG mastermix: 1X NE Buffer 2.1, 1 mM DTT, 100 μM dNTP mix, 1 mM ATP, 0.5 U/μL T4 polynucleotide kinase, and 0.1 U/μL T4 DNA polymerase with ultrapure water. This mastermix (30 μL) was distributed into high-profile strip tubes (0.2 mL), into which 10 μL of aDNA extract was loaded. These strip tubes were placed on a thermocycler at 25°C for 15 minutes, followed by 12°C for 15 minutes.

Blunt end repair (step 1) UDG mastermix: 1X NE Buffer 2.1, 1 mM DTT, 100 μM dNTP mix, 1 mM ATP, 0.5 U/μL T4 polynucleotide kinase, 0.1 U/μL Uracil-DNA glycosylase, and 0.5 U/μL Endonuclease VIII with ultrapure water. This mastermix (30 μL) was distributed into high-profile strip tubes (0.2 mL), into which 10 μL of sedaDNA extract was loaded. These strip tubes were placed on a thermocycler at 37°C for 3 hours. Afterwards, tubes were spun down and 0.2 U/μL T4 DNA polymerase (2.7 μL) was individually pipetted into each well (switching tips between wells). The strips were mixed, spun down, and run on the thermocycler again at 25°C for 15 minutes, followed by 12°C for 15 minutes.

Step 1 clean-up. Both the non-UDG and UDG blunt end repair mixes were purified using a QIAquick PCR Purification Kit (Qiagen, following manufacturers specifications, eluting in 20 μL of EB) to maximize retention of short fragments (the kit claims to retain fragments down to at least 40 bp). All remaining steps were identical for both variants.

Step 2, adapter ligation mastermix (20 μL): 1X T4 DNA Ligase Buffer, 5% PEG-4000, 0.25 μM library adapter mix (P5/P7), and 0.125 U/μL T4 DNA Ligase. Samples were mixed and placed on a thermocycler at 16°C for >15 hours. The next day, samples were purified using a MinElute PCR Purification Kit (Qiagen) following manufacturer’s instructions and eluting in 20 μL of EB.

Step 3, adapter-fill in mastermix (20 μL): 1X ThermoPol Rxn Buffer, 250 μM dNTP mix, 0.4 U/μL BST Polymerase. Libraries were incubated on a thermocycler at 37°C for 30 minutes, followed by 20 minutes at 80°C to heat-inactivate the polymerase without subjecting libraries to another purification step (as prior in-house optimizations have observed silica column purifications to result in a ~50% loss of DNA [data not shown]).

Quantitative PCR (qPCR) on a Bio-Rad CFX96 was used to assess library conversion success using a short amplification assay with priming sites on the ligated adapters (mastermix: 1X KAPA SYBR FAST qPCR Master Mix, 0.2 μM Meyer IS7 primer [P5F], 0.2 μM Meyer IS8 primer [P7R]) (*55*, *56*). Library relative quantification was calculated by comparison to a duplicate dilution series (E^6–E^0 copies/μL; prepared in post-PCR workspace) of custom GBlock (IDT) standards containing the same adapter priming sites outside of the synthetic insert region.

Indexing: once confirmed that the libraries converted successfully, 12.5 μL of library template per sample was indexed with dual unique 8-bp index sequences using fluorescence guided qPCR (mastermix [27.5 μL]: 1X KAPA SYBR FAST qPCR Master Mix, 750 nM Illumina P5 unique forward index primer, 750 nM Illumina P7 unique reverse index primer, and ultrapure water). Fluorescence guided indexing qPCR was run on a Bio-Rad CFX96 for 6-12 cycles (libraries that reached amplification plateau earlier than cycle 12 were removed early and placed at 60°C in a secondary thermocycler, then returned to the Bio-Rad CFX96 for the final extension of the indexing reaction). This technique was used so that each library received only as many PCR cycles as necessary. Amplifying into plateau (running out of PCR reagents) results in heteroduplexes—molecules with single- and double-stranded regions—which can impact size selection via gel excision following electrophoresis due to variable migration speeds (*57*). Indexing qPCR was carried out in post-PCR workspaces using the following cycling conditions: denaturation at 95°C for 5 minutes, then 30 seconds; Extension at 60°C for 45 seconds, repeated for 6-12 cycles, then final extension at 60°C for 5 minutes. All subsequent steps were performed in aDNA dedicated dead air hoods (AirClean workstation) in those spaces with the same UV irradiation and decontamination procedures, but in areas physically separated from pre-PCR ancient DNA labs. Indexed libraries were purified using a MinElute PCR Purification Kit (Qiagen) following manufacturer specifications, eluting in 15 μL of EBT.

Single-stranded library preparation (ssLP). A subset of libraries were also prepared with the ssLP method ssDNA2.0 (*57*, *58*) in order to improve library conversion for capture enrichment. This method is summarized here.

Prior to library preparation, extracts were treated with 0.025 U/μL USER enzyme for 15 min at 37°C to reduce the amount of damage within the molecules while leaving the ends relatively unaffected.

Step 1, dephosphorylation mastermix: T4 RNA Ligase Buffer (1X), Tween-20 (0.05% vol/vol), FastAP (0.0125 U/μL), and ultrapure water dispersed and mixed with 5.25 μL of extract, mixed and run on a thermocycler at 37°C for 10 min, and 95°C for 2 min.

Step 2, ligation of first adapter mastermix: PEG-8000 (20% wt/vol), ATP (0.5 mM), ssAdapter (0.125 μM, CL78/TL110), and T4 DNA Ligase (0.375 U/μL) mixed by repeated inversion on a rotor for 15 minutes total (5 minutes before adding enzyme, and 10 minutes after), and 34.4 μL of mix added directly to each library from the step 1 mix. This new mix was then run on a thermocycler for 37°C for 1 hour, and 95°C for 2 min and then placed in a freezer overnight.

Step 3, bead preparation and immobilization of ligation products: the next day an aliquot of Dynabeads MyOne Streptavidin C1 (20 μL per library) was magnet pelleted and the storage supernatant was removed, followed by two washes with the B&W Buffer (NaCl 0.1 M, Tris-HCl pH 8.0 0.01 M, EDTA pH 8.0 0.001 M, Tween-20 0.05%, SDS 0.5%, ultrapure water) and resuspended in B&W Buffer, from which 100 μL was added to the ligation reaction from the previous day and rotated at room temperature for 20 minutes. Afterwards, beads were pelleted with a magnetic rack and the supernatant was discarded. The beads were then washed with 200 μL of B&W Buffer, again followed by pelleting of the magnetic beads and removal of the supernatant. Next, the beads were washed with 100 μL of Stringency Wash buffer (SDS 0.1 % wt/vol, SSC 0.1 X, ultrapure water) and incubated for 3 min at 45°C. The reaction was pelleted and the supernatant discarded, followed by resuspension in 200 μL of Wash Buffer II (NaCl 0.1 M, Tris-HCl 0.01, EDTA 0.001 M, Tween-20 0.05%, ultrapure water), followed by magnet pelleting and supernatant removal.

Step 4, primer annealing/extension: mastermix of Klenow reaction buffer (1X), dNTPs (0.2 mM), Tween-20 (0.05% vol/vol), CL130 (100 μM), ultrapure water, and Klenow DNA polymerase (0.4 U/μL) added (50 μL per reaction) to step 3 washed beads, mixed, and transferred to thermomixer and incubated at 35°C for 20 min with shaking at 800 rpm. After the incubation, the reaction was washed following the same bead pelleting procedure as step 3.

Step 5, second adapter ligation and elution: a mastermix of T4 DNA Ligase buffer (1 X), PEG-4000 (5% wt/vol), Tween-20 (0.05 % vol/vol), double-stranded adapter (CL53/73 2 μM), T4 DNA Ligase (0.1 Weiss U/μL), and ultrapure water was added to bead reaction from step 4

(100 μL of mix per reaction), mixed, then transferred to a thermomixer at 22°C for 1 hour shaking at 800 rpm. We used a modified version of CL53/73 as described in Psonis et al. (*59*), which does not require a custom sequencing primer. After the incubation, the reaction was washed following the same bead pelleting wash procedure as in step 3/4. Libraries were then eluted in 50 μL EBT, incubated at 95°C for 1 minute, cooled to 25°C, then transferred to low-retention 0.6 mL tubes and stored frozen. Libraries were then treated identically to those generated with dsLP thereafter, including the same qPCR assay and indexing protocols.

#### Capture enrichment

Probe design. In-solution RNA hybridization enrichment was carried out using two primary bait sets.

The first was the PalaeoChip Arctic v1.0 combination bait set (myBaits, Arbor Biosciences; 26). This two-part bait set targets whole mitochondrial genomes from approximately 180 extinct and extant Holarctic fauna (including Proboscideans), as well as the chloroplast genes *trnL*, *rbcL*, and *matK* from approximately 2100 northern plant taxa. The plant (18,672 probes) and animal (57,529 probes) bait sets were combined in the same reaction at proportions of 25% plant and 75% animal. The PalaeoChip bait set was designed and synthesized in collaboration with Arbor Biosciences.

The second bait set was specifically designed to enrich mitochondrial DNA from Proboscideans across both extinct and extant diversity. Probe design incorporated representative mitochondrial genomes from major lineages of Elephantidae, Mammutidae, and *Mammuthus*, including *Elephas maximus* (Clade α, Clade β), *Loxodonta africana*, *Loxodonta cyclotis*, *Palaeoloxodon antiquus*, and multiple mitochondrial haplogroups of *Mammuthus* (Haplogroup DE, Haplogroup C, Haplogroup A, Haplogroup B1, Haplogroup B2). Representatives of *Mammut americanum* diversity were also included (Clade Y, Clade G, Clade A, Clade N, Clade M). Probes were designed from one representative mitochondrial genome per species, clade, or haplogroup, selected from publicly available sequences. Low-complexity regions were masked prior to probe design to avoid nonspecific hybridization. The Proboscidean bait set consisted of 80 bp probes. The underlying DNA oligonucleotide pool was synthesized by Twist Bioscience and converted to RNA hybridization baits in-house following (*60*), which uses enzymatic amplification and in vitro transcription to generate RNA probes from custom oligonucleotide templates.

Capture enrichment, wet-lab. In solution enrichments were carried out using two rounds of the myBaits v5.03 high-sensitivity protocol (Daicel Arbor Biosciences). For each library, 7.5 μL of indexed library template was combined with 4.5 μL of the library block master mix to block enrichment of repetitive and synthetic adapter DNA (using 8 bp xGen blocking oligos synthesized by IDT [0.04 μg/μL], Human COt-1 DNA [0.19 μg/μL], and salmon sperm DNA [0.19 μg/μL]). The myBaits hybridization mix (Hyb N [9X SSPE, 6.25 mM EDTA], 8.75 X Hyb D [50X Denhardt's Sol], 0.25% Hyb S [10% SDS], 1.56 X Hyb R [RNAsecure], 200 ng/rxn of RNA baits [variable by set]) was pre-warmed to 60°C before being combined with the library-block mixture. The combined mix was then incubated for ~20 hours overnight at 58°C for bait-library hybridization. See the myBaits v5.03 manual for full protocol details.

After overnight hybridization, streptavidin beads (Dynabeads MyOne Streptavidin C1) were dispensed (20 μL per reaction), washed with 200 μL of binding buffer (1M NaCl, 0.5 mM Tris-HCl, 0.1 mM EDTA, ultrapure water) per reaction, then resuspended in 20 μL binding buffer per reaction and aliquoted into PCR strips. Baits were captured using 20 μL of the bead binding buffer suspension per library, incubated at 58°C for 2.5 minutes, quickly finger vortexed and spun down, then incubated again for another 2.5 minutes. Beads were pelleted and the supernatant (the non-captured library fraction) was removed and stored at −20°C. The beads were resuspended in 180 μL of 60°C Wash Buffer X (0.08% HYB S, 0.2X Wash Buffer [0.1X SSC, 0.1% SDS, 1 mM EDTA]) per tube and washed four times following the myBaits v5.03 protocol. Beads were resuspended in 18.8 μL EBT, PCR reamplified for 14 cycles, then purified with MinElute columns following manufacturer’s protocols and eluted in 9.05 μL EB. The entire enrichment process was repeated—starting with the hybridization and library mastermixes—reamplifying during the second round for 8 cycles and eluting post-purification in 15 μL EBT.

##### Total quantification, pooling, size-selection, and sequencing

Enriched indexed libraries were quantified using the long-amplification total library qPCR assay on a Bio-Rad CFX96 with priming sites located outside the dual-unique index adapters (mastermix: 1X KAPA SYBR FAST qPCR Master Mix, 0.2 μM Meyer IS5 primer [P5F], 0.2 μM Meyer IS6 primer [P7R]) (*56*, *61*). We used Illumina PhiX Sequencing Control V3 as the qPCR standard in a 10-fold dilution series from 100–0.001 pM.

Enriched and shotgun libraries were pooled by batch to equimolar concentrations. Pools were size-selected with gel excision following electrophoresis for library adapted molecules ranging between 150–500 bp. Gel plugs were purified using the QIAquick Gel Extraction Kit (Qiagen), according to the manufacturer’s protocol. McMaster batches underwent library quality control with an Agilent Tapestation using a High Sensitivity D1000 ScreenTape and were sequenced on an Illumina NextSeq 2000 with 2x50 paired-end sequencing chemistry at the Farncombe Metagenomics Facility (McMaster University). Hakai Institute batches went through library quality control with a QIAxcel Connect System with a DNA High Sensitivity kit (Qiagen) and were sequenced on a NextSeq 1000 with 2x50 paired-end sequencing chemistry at the Marna Genome Lab, Hakai Institute.

#### Bioinformatics

Sequenced reads were demultiplexed in all batches with Illumina DRAGEN secondary analysis software (BCL-Convert v4.3.6).

##### Metagenomic classification

The metagenomic taxonomic classifications reported here are a subset of (*11*) using only libraries where a complete woolly mammoth mitochondrial genome could be reconstructed. See (*11*) for the complete dataset. In short, the eukaryote metagenomic classifications followed a 3-stage approach. First, mapping all filtered *FASTA*s to a comprehensive set of organelle reference genomes from regionally sensical taxa (Pacific Northwest Quaternary References) to remove prokaryotes, nuclear DNA, and any other taxa with poor reference coverage from the filtered set of reads. Then, after deduplicating the map-filtered *FASTA*s, running those reads through *BLASTn* to retrieve the top 500 alignments against a locally stored 2024 copy of the National Centre for Biotechnology Information GenBank Nucleotide Database (NCBI-NT) (*62*, *63*). Finally, processing the map-filtered *FASTA* and *BLASTn* files through *MEGAN7* v7.0.9-beta (*64–66*) to taxonomically classify the reads with a strict set of LCA parameters. See (*11*) for further details.

#### Pre-processing and initial haplogroup screening

Prior to targeted mitochondrial mapping, all samples underwent an initial pre-processing and screening pipeline to assess endogenous content and obtain preliminary haplogroup information. Raw paired-end reads were trimmed and merged using leeHom v1.2.15 (*67*). Merged reads were subsequently filtered for low-complexity sequences and PCR duplicates were removed using SGA v0.10.15 (*68*). The processed reads were then screened for taxonomic signal using euka (*69*). The screening revealed consistent detection of Proboscidea reads across all samples, confirming the presence of endogenous mammoth DNA. In addition, varying proportions of reads assigned to Xerinae (ground squirrels), Bovidae, Equus, and Cricetidae were observed, reflecting expected environmental and sedimentary DNA components (Fig. S1). Relative abundances differed among samples, but Proboscidean reads were consistently recovered at substantial levels, supporting successful recovery of target DNA alongside co-preserved environmental taxa. The presence of Xerinae signal is consistent with the depositional context of coprolites attributed to ground squirrels. Reads assigned to the order Proboscidea were extracted per sample and remapped using `soibean` (*70*). The custom made `soibean` graph using the `soibean`*Harvest* pipeline (https://github.com/grenaud/vgan) included two representative haplotypes per haplogroup across the major mammoth mitochondrial clades (Clade1/HapC: KX027568, KX027500; Clade1/HapDE: DQ316067, MG334281; Clade1/HapF: NC015529, KX027517; Clade2/HapA: KX176751, EU153450; Clade3/HapB1: KX027531; Clade3/HapB2: MF579942, MF579939), together with the deeper mammoth lineages Krestovka and Adycha, in order to capture shared haplogroup-defining variation while reducing the influence of private or sample-specific mutations. This approach provides per-sample haplogroup probability estimates (Fig. S2) and thus an initial characterization of mitochondrial haplogroup composition prior to full sequence reconstruction. For samples SC9 and SC10, which yielded insufficient endogenous reads for full mitogenome reconstruction, haplogroup assignment from the `soibean` output was used as the final result, placing SC9 in haplogroup C and SC10 as carrying a mixture of haplogroups C and DE.

#### Exploratory mapping and damage assessment

Exploratory mitochondrial genomes were assembled with the following reference mapping approach. Demultiplexed *FASTQ* files were converted to bam files with fastq2bam (https://github.com/grenaud/BCL2BAM2FASTQ), then trimmed and merged with leeHom using ancient DNA specific parameters (--ancientdna). Reads were mapped to a regionally sensical species reference with network-aware-BWA (*71*); https://github.com/mpieva/network-aware-bwa) with a maximum edit distance of 0.01 (-n 0.01), allowing for a maximum two gap opening (-o 2), and with seeding effectively disabled (-l 16500). Mapped reads that were merged or unmerged but properly paired were extracted with libbam (https://github.com/grenaud/libbam), collapsed based on unique 5’ and 3’ positions with biohazard (https://bitbucket.org/ustenzel/biohazard) (for PCR deduplication), filtered to only retain reads with a >30 map quality and minimum fragment length of 24 bp using samtools v1.18 (*72*); https://github.com/samtools/samtools). These bam files were then merged by midden sample and input into mapDamage v2.3.0 (*73*, *74*). The outputs of six mammoth mitogenome libraries were then plotted together in Rstudio (*75*). Terminal nucleotide misincorporations and short fragment lengths are useful characteristics for confirming that sequence data originates from old DNA and not contemporary contaminants (*76–80*). We used mapDamage and metaDMG v0.37 (*81*) to assess damage patterns of both the *Mammuthus* mapped libraries and the total metagenomic signal from libraries where a *Mammuthus* mitochondrial genome could be reassembled.

*Holi/metaDMG* metagenomic damage. The *holi* pipeline was run with modifications from the Kap København protocol (*82*). Individual raw fastq files were first converted to fasta format with seqtk v1.3-r114-dirty (https://github.com/lh3/seqtk), then mapped to the RefSeq bacteria database with blastn v2.10.0+ (flags: -task megablast, -evalue 1e-5, -max_target_seqs 5, -perc_identity 98, -qcov_hsp_perc 90; 83). The resulting list of bacterial mapping reads were compiled for forward and reverse reads and subsequently removed from the fastq files using bbmap v39.06 (https://sourceforge.net/projects/bbmap/). Poly-A and poly-T tails and remaining adapter sequences were removed with fastq-tools v0.8.3 (https://github.com/dcjones/fastq-tools/blob/master/README.md). Low complexity and short reads were removed, indexed, and deduplicated using SGA v0.10.15 (*68*) with a dust threshold of 1 and a minimum read length of 30. All filtered fastq files belonging to the same sample were merged, then indexed and deduplicated using sga. Preprocessed reads from each sample were then mapped to 11 databases using bowtie2 v2.5.0 (*84*). Databases used include Arctic Fauna (*82*), PhyloNorway (*18*), NCBI NT (*85*), and the following RefSeq databases: bacteria, invertebrates, chloroplast, mitochondria, vertebrate mammals, other vertebrates, other eukaryotes, and others (*86*). Resulting sam files were sorted using sambamba v0.8.2 (*87*) and merged for each sample using samtools. The merged sam file for each sample was run through metaDMG-core v0.38.0 (*81*) to generate LCA and damage profile results. For the *metaDMG* significance/damage plots, these highlight taxa with a sufficient amount of C-T and G-A misincorporations to exceed thresholds that these taxa have strong support of being ancient. Taxa that fall below these thresholds are not necessarily contaminants, but rather simply lack the abundance of data to demonstrate that they have the statistical significance to be robustly classified as being ancient. See (*11*) for additional damage data on the total metagenomic signal.

#### Read processing and competitive mapping

For targeted mitochondrial genome reconstruction, raw paired-end Illumina reads were adapter-trimmed and quality-filtered using cutadapt v3.5 (*88*), discarding reads shorter than 25 bp for SC5, 9, 10 and shorter than 30bp for SC13 and 15, and applying a quality trimming threshold of -q 30. Overlapping read pairs were subsequently merged using FLASH v1.2.11 (minimum overlap: 10 bp, maximum overlap: 50 bp, maximum mismatch ratio: 0.1; 89). For sample SC5, 9, 10, only merged reads were retained for downstream analyses. For samples SC13 and SC15, both merged and unmerged read pairs were carried forward to maximize read recovery for haplotype-resolved reconstruction.

All samples were mapped competitively against a combined reference consisting of a woolly mammoth mitochondrial genome (KX027500), the human mitochondrial genome (NC_012920), and the Richardson's ground squirrel mitochondrial genome (*Urocitellus richardsonii*; NC_031209), using BWA v0.7.17-r1188 (*71*) with the aln algorithm. Competitive mapping against all three references simultaneously ensures that reads with affinity to more than one genome are assigned to the best-matching reference, thereby minimizing misassignment of contaminating human or ground squirrel reads to the mammoth reference (*90*). Seeding was disabled (-l 16500), the maximum number of gap opens was set to two (-o 2), and a mismatch threshold of 0.04 was applied throughout. Only reads achieving a minimum mapping quality of ≥ 30 were retained (samtools v1.13). Following competitive mapping, reads assigned to the human and ground squirrel portions of the combined reference were discarded, and only reads mapping to the mammoth mitochondrial genome were carried forward. Retained bam files were coordinate-sorted, indexed, and deduplicated using samtools rmdup (see Table S2 for mapping statistics).

#### Mitochondrial genome reconstruction for Late Pleistocene samples

SC9 yielded insufficient reads for full mitogenome reconstruction (3727 unique mapped reads) and haplogroup assignment from the initial `soibean` screen was used as the final result. SC10 similarly recovered too few reads (3,019 unique mapped reads) for haplotype-resolved reconstruction and the initial `soibean` screen assignment identified the presence of haplogroups C and DE. For SC5, which showed no evidence of mixed haplotype signals, the deduplicated bam file was imported into Geneious v10.2.6 (*91*) and a consensus sequence was called requiring a minimum coverage of 3× and a base call threshold of 65%.

For SC13 and SC15, haplotype-resolved mitogenome reconstruction was performed using SOURCEry (*92*). SOURCEry resolves mixed mitochondrial signals by first identifying diagnostic SNP positions that distinguish the constituent haplotypes, and then inferring expected allele frequencies at non-diagnostic positions based on the estimated haplotype mixture proportions. Using both diagnostic and non-diagnostic positions, all reads — including those that carry no informative SNPs — are assigned to haplotypes according to the genome-wide read ratio, while explicitly accounting for mapping bias introduced by reference choice — that is, the tendency for reads derived from a haplotype more divergent from the reference to map at lower rates or with systematically higher mismatch rates than reads more closely related to the reference. By modeling and correcting for this bias, SOURCEry produces haplotype-specific read assignments that more accurately reflect the true mixture proportions and enables reconstruction of both constituent mitogenomes from a single library.

Diagnostic SNPs were defined using the same haplogroup overview alignment described above for `soibean`. Reconstructed mitochondrial haplotypes were consistent with the haplogroups previously identified using `soibean`, confirming the presence of two haplotypes in each sample (Fig. S3 and S4). Dataset-specific values of the parameter `--max_dev` were used (0.33 for SC13; 0.4 for SC15). SC13 showed relatively high coverage across diagnostic SNPs and a haplotype mixture ratio clearly deviating from an equal (0.5/0.5) mixture, allowing a stricter threshold. In contrast, SC15 had fewer total reads mapping to the mitogenome and therefore lower coverage across informative sites, and additionally exhibited a haplotype ratio closer to 0.5/0.5, reducing statistical power to confidently assign reads to the respective haplotypes. Because these factors increase the influence of stochastic sampling variance on observed allele frequencies, a slightly more permissive threshold was used for SC15. The parameter `--max_dev` defines the maximum tolerated deviation between observed allele frequencies at diagnostic SNPs and the expected genome-wide haplotype mixture ratio. It therefore controls how strictly individual SNPs are required to conform to the inferred two-haplotype mixture model, helping to exclude sites affected by local divergence or sampling noise while retaining informative positions for read assignment.

The resulting haplotype-specific bam files were imported into Geneious and consensus sequences were called as described above (minimum 3× coverage, 65% base call threshold).

#### Mitochondrial genome reconstruction for SC14 (700 ka)

The SC14 libraries presented an unusual combination of challenges — extreme age and fragmentation, substantial ancient DNA damage, and a high background of environmental DNA derived from the coprolite matrix — that made balancing mapping sensitivity and specificity critical: overly strict parameters risk discarding genuine but damaged or divergent endogenous reads, while overly permissive parameters risk incorporating reads from contaminating taxa that share conserved mitochondrial regions with mammoths. We therefore mapped reads under four progressively relaxed stringency regimes, using the stricter strategies to anchor high-confidence base calls and the more permissive strategies to fill coverage gaps, with a priority-based consensus approach ensuring that less stringent mappings only contribute where stricter approaches provide no information. The four stringency regimes, referred to hereafter as **exact**, **restrictive**, **relaxed**, and **permissive**, differed in minimum read length, mismatch tolerance, gap allowance, and inclusion of merged versus unmerged read fractions.

To maximize the recovery of endogenous mammoth reads while minimizing the contribution of reads derived from conserved regions shared with contaminating taxa, all mapping was performed against a combined reference consisting of a *trogontherii*-like mammoth mitogenome (P045), the human mitochondrial genome (NC_012920), and the Richardson's ground squirrel mitochondrial genome (*Urocitellus richardsonii*; NC_031209; 90).

Adapter trimming, quality filtering and read merging were performed as described above. For the most stringent preprocessing workflow, reads shorter than 16 bp were discarded; all other workflows used a minimum read length of 25 bp (see Table S3 for preprocessing statisctics). All alignments were performed with BWA aln with seeding disabled (-l 16500).

The **exact** strategy used only merged reads of at least 16 bp, aligned with BWA aln using -n 0.9 and -o 0; reads were filtered with SAMtools view to retain alignments with mapping quality ≥ 30 (-q 30) as well as reads with mapping quality of 0, and exact matches were subsequently isolated with BAMtools v2.5.2 (*93*) using bamtools filter -tag XM:0, thereby retaining only reads with zero mismatches to the reference.

Reads mapping with a mapping quality of 0 were retained at this stage because competitive mapping against divergent references can produce MAPQ 0 alignments in short, highly conserved mitochondrial regions that are sequence-identical between mammoth and potential contaminant taxa. To characterize the extent and genomic distribution of these regions, pairwise divergence between each mammoth haplogroup representative and the Krestovka outgroup was calculated across the mitogenome in non-overlapping 25 bp windows using a custom script (https://github.com/balekas/mammoth-coprolite-analysis), alongside the minimum divergence observed across human (Homo sapiens; NC_012920) and the two ground squirrel references (*Urocitellus richardsonii*, NC_031209; *U. parryii*, NC_059785) relative to Krestovka. Five windows reaching zero divergence from at least one contaminant reference were identified, all falling within the 16S rRNA and ND1–ND2 region (positions ~2,389–5,214 bp; Fig. S5A).

To further assess the potential contribution of human mitochondrial DNA contamination under the exact mapping strategy, we simulated 100,000 human mitochondrial fragments using Gargammel v1.1.4 (*94*), without post-mortem damage and with a log-normal fragment length distribution approximating that observed in SC14 (location parameter = 3.35, scale parameter = 0.25; expected mean fragment length = 29.4 bp). Single-end 75 bp reads were generated using the Illumina HiSeq 2500 sequencing error profile implemented in ART v2.5.8. Simulated reads were adapter-trimmed and quality-filtered using cutadapt as described above (-q 30, minimum fragment length of 16 bp) and competitively mapped against the same combined reference containing the *trogontherii*-like mammoth (P045), human, and Richardson's ground squirrel mitogenomes. Mapping and filtering followed the exact strategy described above, except that reads with mapping qualities of 0 or ≥25 were retained.

Of the 100,000 simulated human mitochondrial reads, 30,539 were retained following competitive mapping, duplicate removal, and zero-mismatch filtering, of which only 177 (0.58%) mapped to the mammoth mitochondrial reference. All 177 reads had a mapping quality of 0 and were restricted to 18 discrete regions, collectively spanning 481 bp (2.96%) of the mammoth mitochondrial genome. Notably, 75.7% of these reads overlapped intervals within 50 bp of the five previously identified zero-divergence positions, with 65.0% associated with the two conserved regions within the 16S rRNA gene (Fig. S5B). These results corroborate the divergence analysis, demonstrating that human mitochondrial cross-mapping under the exact mapping strategy is infrequent and largely restricted to highly conserved regions. Excluding MAPQ 0 reads would therefore risk introducing artificial coverage gaps in these regions. Conversely, the zero-mismatch requirement prevents spuriously mapped human reads from introducing non-reference nucleotide states, although reinforcement of reference alleles at variable positions cannot be excluded.

The **restrictive** strategy used merged reads of at least 25 bp with BWA aln settings -n 0.3 and -o 1. The **relaxed** strategy used merged and unmerged read pairs of at least 25 bp with BWA aln settings -n 0.04 and -o 1, corresponding to the default BWA mismatch tolerance. The **permissive** strategy likewise used merged and unmerged read pairs of at least 25 bp but with the most lenient settings (-n 0.01, -o 1), which are similar to common aDNA standard parameters (*95*). After alignment, bam files were sorted, indexed, restricted to the mammoth mitochondrial component of the concatenated reference, and deduplicated with samtools rmdup (see Table S4 for mapping statistics of SC14).

Mapping stringency strongly influenced read recovery and coverage (Fig. S6). The exact mapping retained 3,573 reads (mean length 32.0 bp; mean coverage 6.9×), compared to 2,801 reads (33.9 bp; 5.7×) for the restrictive strategy, 14,377 reads (34.3 bp; 29.8×) for the relaxed strategy, and 18,198 reads (33.7 bp; 36.9×) for the permissive strategy. Decreasing stringency substantially increased coverage while producing only minor differences in mean fragment length, consistent with recovery of additional short but authentic molecules under more permissive alignment settings (Fig. S6).

Consensus sequences were first generated independently in Geneious from each of the four mapping strategies, requiring a minimum coverage of 3× and a minimum base agreement of 65% to call a nucleotide. These strategy-specific consensus sequences were then aligned with MAFFT v7.490 (*96*, *97*) using the --auto option and combined using a custom priority-consensus Python script (https://github.com/balekas/mammoth-coprolite-analysis), in which the sequence order in the input alignment determines priority: bases recovered under more stringent mapping regimes were given precedence, and less stringent mappings contributed only at positions where stricter approaches yielded no information (i.e. positions covered by N or a gap in all higher-priority sequences). Columns representing insertions relative to the highest-priority sequence were excluded to prevent artefactual sequence extension from permissive alignments. The per-position contribution of each mapping strategy to the final consensus sequence across the mitogenome is shown in Figure S7. Finally, every SNP supported exclusively by the permissive mapping strategy was inspected manually before acceptance into the final consensus sequence and masked where the base call could not be confirmed unambiguously from the read evidence.

To assess potential reference bias in the final consensus, the full mapping and reconstruction procedure was additionally repeated using four alternative references: the

Krestovka mammoth mitogenome, the Adycha mammoth mitogenome, *Elephas maximus* (NC_005129), and *Loxodonta africana* (NC_000934). Pairwise comparison of the consensus sequences reconstructed using the different reference genomes showed that all resulting sequences were >99.89% identical when considering only positions with unambiguous base calls in both sequences (i.e. excluding sites containing N or IUPAC ambiguity codes in either sequence). The consensus sequences were aligned with MAFFT (--auto) together with the same set of reference mitogenomes used for haplogroup assignment in the `soibean` and subsequent SOURCEry analyses, with the addition of a North American specimen from Wyoming (KX027556). Phylogenetic relationships were inferred using IQ-TREE v2 (*98*) with ModelFinder and branch support assessed with 1,000 ultrafast bootstrap replicates.. All SC14 consensus sequences reconstructed from different references occupied the same phylogenetic position relative to other mammoth mitochondrial lineages (Fig. S8). Among the alternative reconstructions, the consensus generated using the *trogontherii*-like P045 reference showed the highest completeness and was therefore used for downstream analyses. Following manual inspection, all ambiguous base calls were conservatively converted to N, resulting in a final consensus that is 90.2% complete.

#### Phylogenetic analysis and molecular clock dating

All Bayesian phylogenetic and molecular clock analyses were performed in BEAST v1.10.4 (*36*), by sampling the posterior distribution using Markov chain Monte Carlo (MCMC) with chains of length 100 million generations, executed on the CIPRES Science Gateway (*99*). Convergence to the stationary distribution was assessed in Tracer v1.7.2 (*100*) by confirming that effective sample sizes (ESS) exceeded 200 for all parameters.

##### *Initial dating using the Chacón-Duque et al. framework*

Initially, SC14 was incorporated into the alignment and BEAST configuration of Chacón-Duque et al. (*7*), which comprised a partitioned proboscidean mitogenome alignment including representatives of *Mammuthus*, *Elephas* and *Loxodonta*. The dataset was partitioned into six subsets (rRNA, D-loop, coding positions 1, 2 and 3, and tRNA). An HKY+G+I substitution model was applied to the rRNA, D-loop and coding partitions, and HKY+I to the tRNA partition, together with a strict molecular clock and a Skygrid coalescent tree prior. A normally distributed node calibration prior centered at 5.3 Ma (StDev = 0.5 Ma) was placed on the divergence between Asian elephants (*Elephas*), mammoths (*Mammuthus*) and African elephants (*Loxodonta*) following van der Valk et al. (*5*). SC14 was treated as an undated tip and its age was estimated using the single-sample tip-dating approach described in ref (*7*), assigning a uniform prior spanning 1 ka to 2 Ma. Under this framework, SC14 returned a mean tip date of approximately 960 ka (95% HPD: 675 ka – 1.23 Ma), older than expected given the stratigraphic constraints placing SC14 younger than the Matuyama–Brunhes geomagnetic reversal (780 ka) and older than the Gold Run tephra (688 ± 44 ka). Inspection of the posterior distribution of the tree root height suggested that while the sequence data support a younger root age, the 5.3 Ma node prior does not provide sufficient constraint to allow the posterior to reach those younger values, leaving the root age poorly resolved. This uncertainty at the root propagates through the tree, resulting in inflated age estimates for the oldest tips including SC14 (Fig. S9). We therefore developed an independent dating framework better suited to the time depth of our specimen.

##### *Development of an independent dating framework*

A new alignment was assembled comprising 166 directly radiocarbon-dated *Mammuthus* mitogenomes with a minimum of 80% completeness (Table S5). Several deliberate departures from ref (*7*) configuration were made: (i) the alignment was restricted to *Mammuthus* only, excluding outgroup proboscidean sequences; (ii) while the substitution model was kept essentially identical (HKY+G+I), the alignment was not partitioned. A comparison of partitioned and unpartitioned runs on the same dataset showed no meaningful difference in tip date estimates or tree parameters (Fig. S10). Distributional overlap between the two sets of posteriors was quantified using the Bhattacharyya coefficient (BC; (*101*). BC values range from 0 (no overlap) to 1 (identical distributions), and all four compared parameters yielded BC $\geq 0.986$, confirming near-complete overlap between the partitioned and unpartitioned posteriors. The unpartitioned model was therefore preferred for simplicity and inclusiveness; (iii) the Skygrid coalescent tree prior used in ref (*7*) was replaced with a constant population size coalescent prior. The Skygrid model, while flexible, is poorly suited to datasets with strong population structure, as is the case for *Mammuthus*, where the existence of multiple deeply divergent mitochondrial clades can cause the model to fit demographic noise rather than meaningful population size changes (*102*); (iv) clock model selection was performed using the generalized stepping-stone marginal likelihood estimator implemented in BEAST, comparing a strict clock against an uncorrelated lognormal relaxed clock. The relaxed clock was strongly favored with a Bayes factor of 7.929 (*103*), and all subsequent analyses were therefore conducted under the relaxed clock model. All parameters were assigned proper probability distributions. In the relaxed clock model, the mean substitution rate parameter (ucld.mean) was assigned a lognormal prior with mean $1 \times 10^{-8}$ substitutions per site per year and standard deviation $1 \times 10^{-8}$. The effective population size parameter (popSize) of the constant-size coalescent prior was assigned a gamma prior (shape = 10, scale = 50,000), providing a broad but proper distribution across plausible population sizes. The prior mean substitution rate is consistent with published mitochondrial substitution rate estimates for proboscideans, which are approximately half those estimated for primates, likely reflecting the larger body size, longer generation time, and lower metabolic rate characteristic of this order (*104*, *105*). The breadth of the lognormal prior allows substantial uncertainty in the substitution rate while remaining within the range reported for large mammals more generally (*106*, *107*). The substitution rate prior therefore provides weak temporal information but does not act as a strong external calibration. Instead, the relatively broad lognormal distribution constrains rates to a biologically realistic range while allowing the data to inform divergence time estimates.

Under this framework, SC14 was first dated using the single-sample approach, assigning a wide uniform prior of 1 ka–2 Ma to its tip age. Because all other calibration points in the dataset were radiocarbon-dated specimens concentrated within the last ~50 ka, while SC14 was expected to be substantially older, the default uniformOperator on the tip age parameter was insufficient to efficiently explore the full prior range, which spans several orders of magnitude. Operators that propose parameter updates on a linear scale can struggle to efficiently traverse such broad temporal ranges, particularly when most other calibrated tips occupy a much narrower and younger time interval. In analyses that sampled from the prior only, this resulted in poor mixing of the chain, with the SC14 age parameter showing extended periods without movement (flat trace segments). This behavior also affected other time-dependent parameters in the model, including node ages and clock rate-related parameters, indicating that the chain was unable to efficiently explore alternative temporal configurations once it entered certain regions of parameter space. To improve sampling efficiency across this broad prior space, an additional randomWalkOperator was specified for the SC14 tip age parameter. The randomWalkOperator allows proposals that scale with the current parameter value, enabling more efficient movement between distant regions of the prior, while the uniformOperator continues to facilitate fine-scale local exploration. This combination substantially improved mixing behavior of the SC14 age parameter and associated model parameters in both our sampling from the prior and the posterior. With this operator configuration, SC14 yielded a mean age estimate of 745 ka (95% HPD: 100 ka–1.3 Ma). The wide HPD interval reflects the limited molecular clock signal available for a single highly degraded specimen that lies far outside the temporal density of available calibration points. However, this uncertainty has limited impact on downstream analyses, because SC14 is subsequently incorporated into the dataset as a calibrated tip, thereby contributing an additional deep-time calibration point for all downstream molecular clock analyses.

To evaluate the performance of our molecular dating framework, we applied it to eight mammoth mitogenomes with independent radiocarbon age estimates that were previously analyzed using the approach of Chacón-Duque et al.. These samples provide an external temporal benchmark with associated uncertainty, allowing comparison of accuracy and precision between methods. Overall, our estimates show strong agreement with the calibrated radiocarbon age ranges, with posterior mean ages typically falling close to the independently inferred dates (Fig. S11). Compared to the estimates of Chacón-Duque et al., our approach tends to infer slightly younger ages and consistently produces narrower 95% HPD intervals, indicating improved temporal precision. For three of the four oldest samples, our framework yields mean age estimates that more closely approximate the radiocarbon-based age ranges than those reported by Chacón-Duque et al., suggesting improved performance in deeper time. For the younger samples, both approaches perform similarly well, with largely overlapping HPD intervals and mean estimates close to the radiocarbon age ranges. Across all eight samples, the HPD intervals include the radiocarbon age estimate in all but two cases (one sample for each method). Importantly, this comparison attempts to reconstruct ages inferred from radiocarbon dating, which are themselves estimates with associated uncertainty, using genomic data that introduce additional sources of variance. Perfect agreement is therefore not expected, and minor deviations between molecular and radiocarbon age estimates should be interpreted within the context of uncertainty inherent to both approaches. Together, these results demonstrate that our framework produces age estimates consistent with independent chronological constraints while reducing uncertainty, supporting its suitability for dating specimens approaching or exceeding the radiocarbon limit.

##### *Final integrated dating*

An additional 17 specimens inferred to predate 120 ka based on Chacón-Duque et al. (2025) were evaluated using the same single-sample tip-dating approach (Fig. 4). One specimen (EID18) was excluded due to low mitogenome completeness (<80%), leaving 16 samples for downstream analyses. For the final age estimation, SC14 was assigned a tip date of 712 ka with an uncertainty of ± 68 ka, specified in the BEAST tip dates panel, which implements a uniform prior over the interval 644–780 ka. This range is directly informed by the stratigraphic position of SC14, constrained to be younger than the Matuyama–Brunhes geomagnetic reversal (780 ka) and older than the Gold Run tephra (688 ± 44 ka), with the outer bound of the uniform prior corresponding to the outer uncertainty of the tephra date. With SC14 now serving as an additional deep calibration point, the sampling of tip age parameters was well-behaved under the standard uniformOperator alone, and no additional operators were required.

Single-sample dating of the Krestovka specimen produced a bimodal posterior distribution for its tip age, reflecting topological uncertainty regarding whether Krestovka or SC14 represents the earliest diverging lineage within the reduced dataset used for this analysis. When only a limited number of deep lineages are included, the deepest split in the tree is weakly resolved, allowing the root position to alternate between the branches leading to Krestovka and SC14. Because SC14 is constrained by stratigraphic evidence, this topological ambiguity results in two alternative age solutions for Krestovka.

Following recent approaches that evaluate support for alternative evolutionary hypotheses using posterior MCMC samples (*108*), we quantified how frequently each lineage occupied the deepest position in the tree. To do so, the position of the root relative to Krestovka and SC14 was evaluated across posterior trees using a custom R script that identified which of the two taxa diverges first from the root in each post-burn-in tree. Of the posterior trees, 3,922 placed Krestovka basal to SC14 and 3,052 placed SC14 basal to Krestovka, corresponding to conditional posterior probabilities of 0.56 and 0.44, respectively, when considering only trees in which one of these two lineages occupied the root position.

To assess whether this imbalance reflected signal in the sequence data or prior expectations imposed by the model, the same procedure was applied to a prior-only analysis performed under identical model settings but with sequence data removed. In the prior sample, 3,208 trees placed Krestovka basal to SC14 and 1,420 placed SC14 basal to Krestovka, indicating that the prior alone already permits both root configurations and that the posterior distribution remains broadly consistent with prior expectations. Together, these results indicate limited phylogenetic information available to resolve the deepest divergence in this restricted dataset.

When additional deep lineages are included — either other early mammoth specimens or *Elephas maximus* — the topology consistently places Krestovka basal to SC14, resolving the bimodality observed in the single-sample dating analysis. Given this broader phylogenetic context, the older mode of the bimodal posterior distribution was retained for the final Krestovka age estimate. To enforce this constraint, the uniform tip date prior for Krestovka was bounded between 644 ka and 2 Ma, preventing placements younger than the stratigraphically constrained SC14 specimen.

##### *Final phylogenetic reconstruction*

A final phylogenetic analysis was performed to place all specimens in a dated framework. The alignment comprised the 166 radiocarbon-dated *Mammuthus* mitogenomes used for the clock calibration, the newly reconstructed sequences from this study (SC5; SC13 and SC15, each contributing two haplotype-resolved mitogenomes; and SC14), and the 16 deep-time specimens redated above. All specimens were assigned fixed tip dates corresponding to the mean age estimates obtained from the single-sample dating analyses, with temporal uncertainty incorporated by specifying the 95% HPD intervals as tip date uncertainty ranges in BEAST. No additional tip dating was performed in this run. The analysis used the same model settings as described above (relaxed clock, HKY+G+I, constant coalescent) and was run for 100 million MCMC generations on the CIPRES Science Gateway, with convergence to the stationary distribution confirmed in Tracer v.1.7.2. The maximum clade credibility tree was summarized using TreeAnnotator v1.10.4 (distributed with BEAST) and visualized in FigTree v1.4.4 (http://tree.bio.ed.ac.uk/software/figtree/).

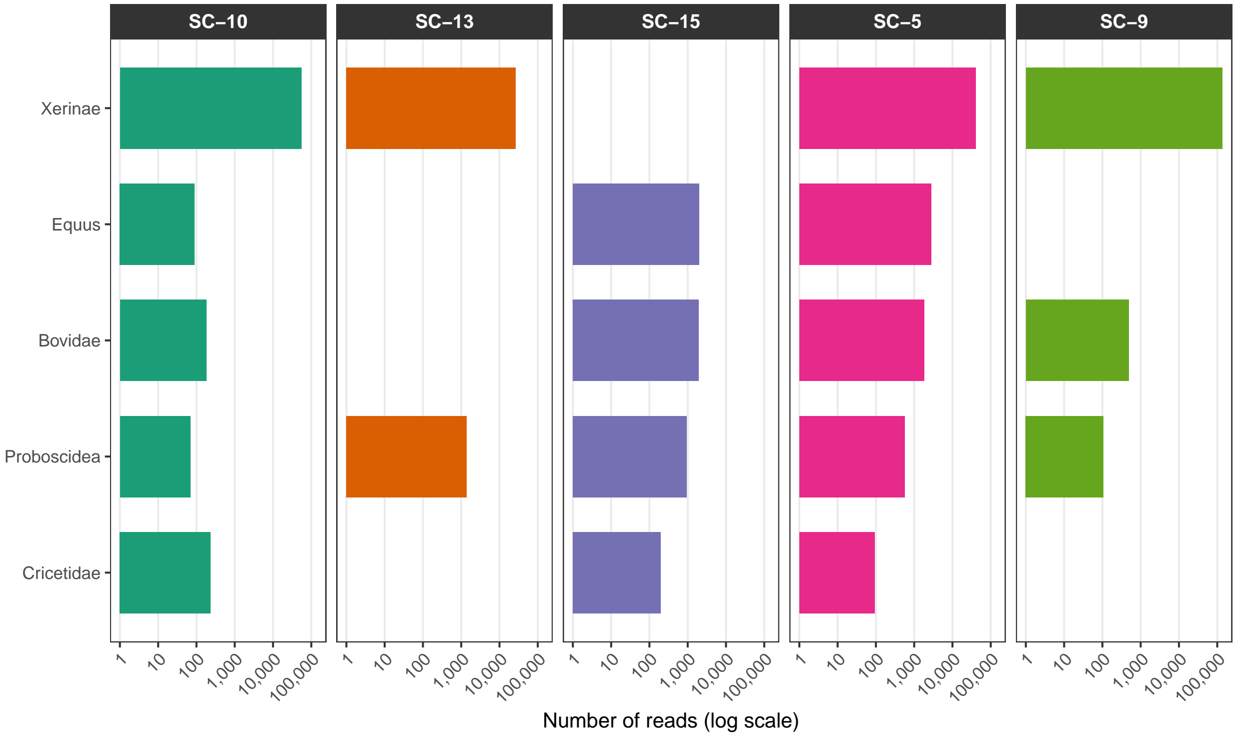


**Fig. S1.**
Euka output for reads assigned to Xerinae (ground squirrels), Equus, Bovidae, Proboscidea, and Cricetidae for each sample (SC10, SC13, SC15, SC5, SC9).

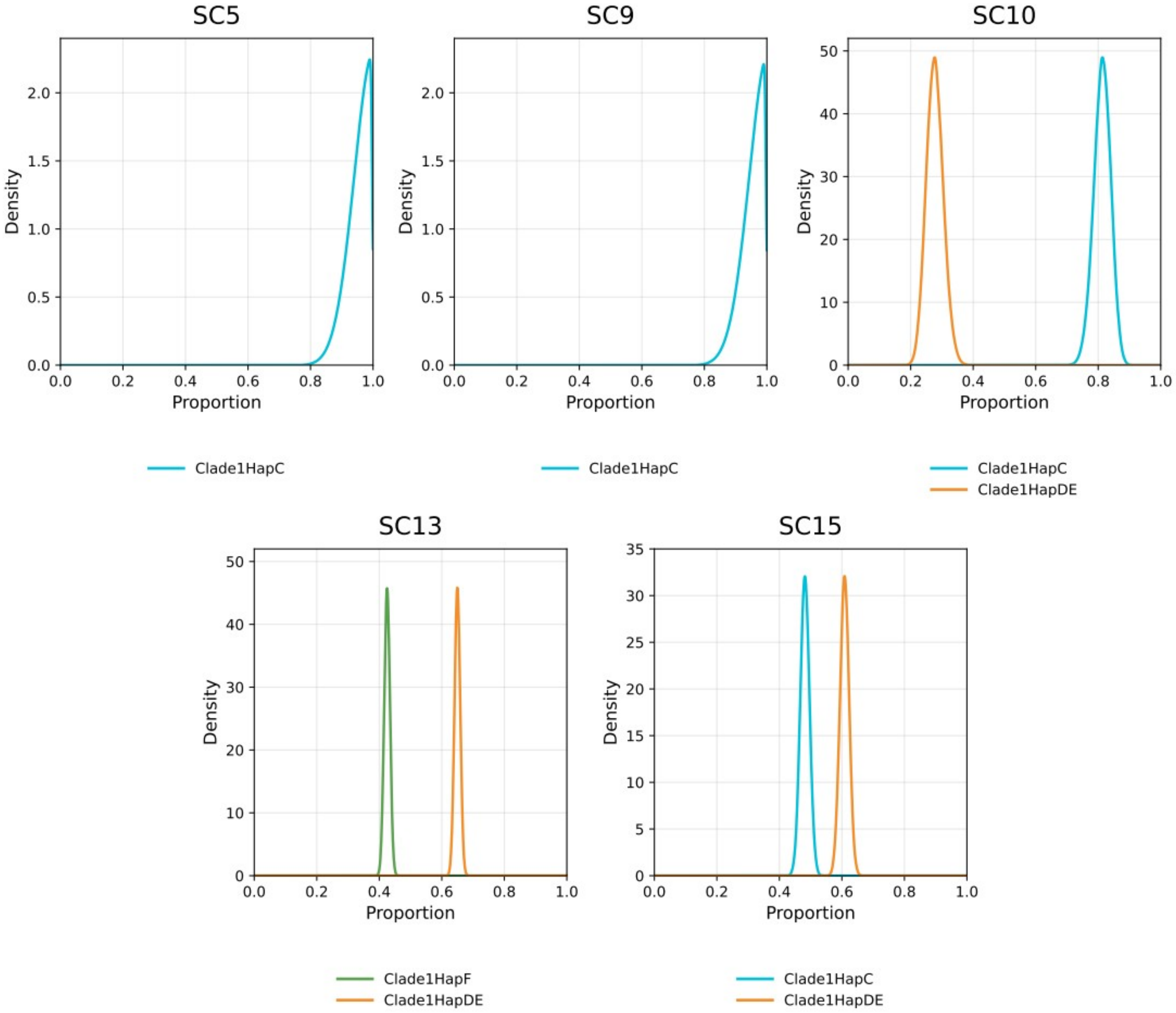


**Fig. S2. Initial mitochondrial haplogroup probability estimates from `soibean` screening.** Kernel density estimates of mitochondrial haplogroup proportions inferred by `soibean` for each sample (SC5, SC9, SC10, SC13, SC15) following initial taxonomic screening with euka. The `soibean` reference database included two representative haplotypes per haplogroup to capture shared haplogroup-defining variation while minimizing the influence of private mutations. Colors indicate haplogroups (Clade1HapC = blue, Clade1HapDE = orange, Clade1HapF = green).

Single peaks indicate libraries dominated by one haplogroup (e.g. SC5, SC9), whereas multiple peaks indicate mixed haplogroup signal (SC10, SC13, SC15). For low-coverage samples that did not yield complete mitogenomes (SC9 and SC10), haplogroup assignment from `soibean` was used as the final classification.

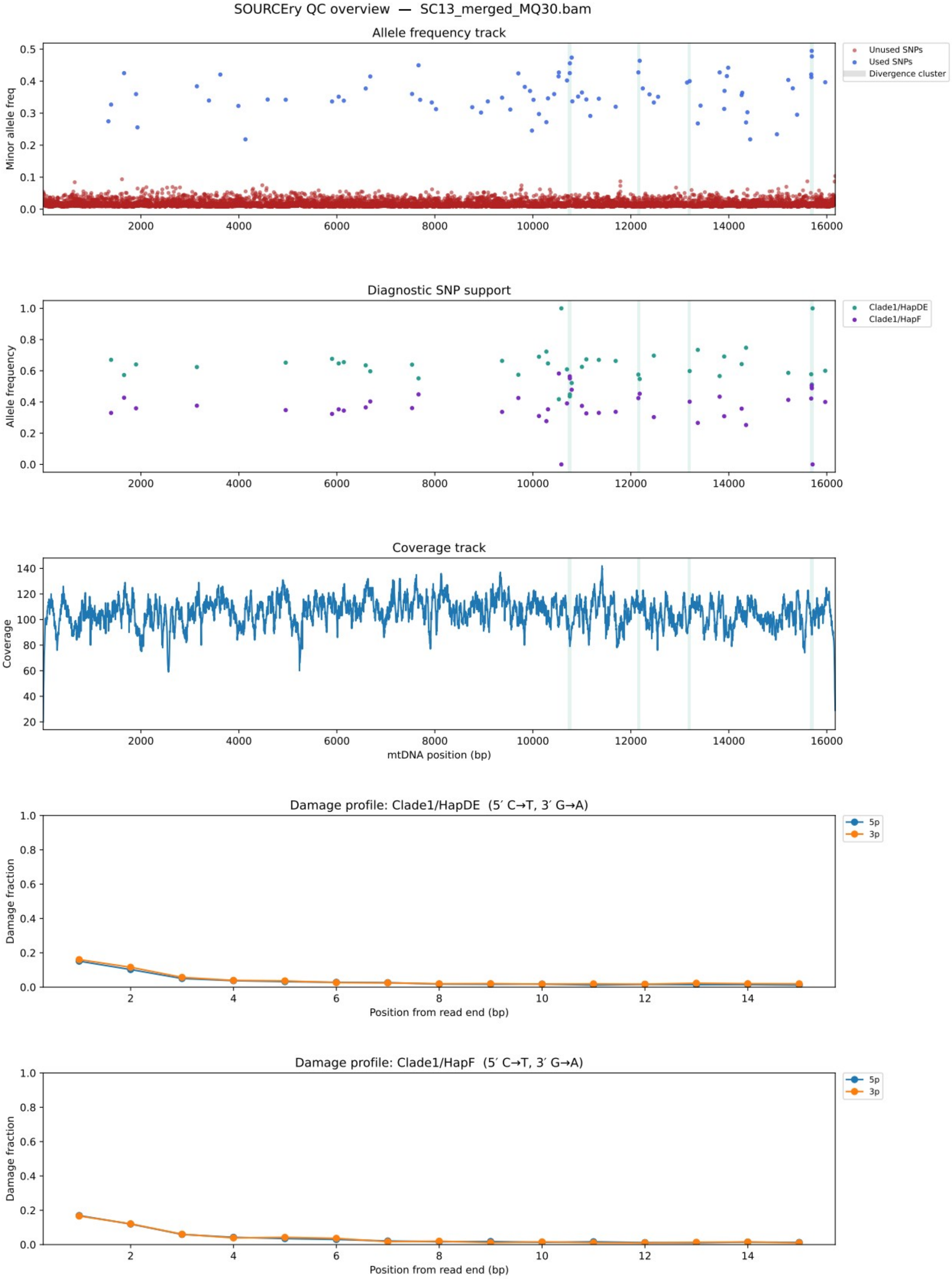

SOURCEry QC overview — SC13_merged_MQ30.bam
Allele frequency track
Minor allele freq
0.0 0.1 0.2 0.3 0.4 0.5
2000 4000 6000 8000 10000 12000 14000 16000
Unused SNPs
Used SNPs
Divergence cluster
Diagnostic SNP support
Allele frequency
0.0 0.2 0.4 0.6 0.8 1.0
2000 4000 6000 8000 10000 12000 14000 16000
Clade1/HapDE
Clade1/HapF
Coverage track
Coverage
20 40 60 80 100 120 140
2000 4000 6000 8000 10000 12000 14000 16000
mtDNA position (bp)
Damage profile: Clade1/HapDE (5′ C→T, 3′ G→A)
Damage fraction
0.0 0.2 0.4 0.6 0.8 1.0
2 4 6 8 10 12 14
Position from read end (bp)
5p
3p
Damage profile: Clade1/HapF (5′ C→T, 3′ G→A)
Damage fraction
0.0 0.2 0.4 0.6 0.8 1.0
2 4 6 8 10 12 14
Position from read end (bp)
5p
3p

**Fig. S3. SOURCEry QC overview for haplotype separation in SC13.**

Plots show minor allele frequencies across the mitogenome, allele frequencies at diagnostic SNPs supporting the inferred haplotype mixture ratio, sequencing coverage across the mitochondrial genome, and nucleotide misincorporation patterns characteristic of ancient DNA damage for each reconstructed haplotype. Grey shaded regions indicate locally divergent SNP clusters excluded from mixture ratio estimation. Allele frequency distributions form two distinct bands centred around ~0.35 and ~0.65, consistent with the inferred mixture ratio of 0.35/0.65 for HapF and HapDE, respectively. This two-band pattern reflects the expected allele frequency signal for a mixture of two mitochondrial haplotypes present at unequal proportions.

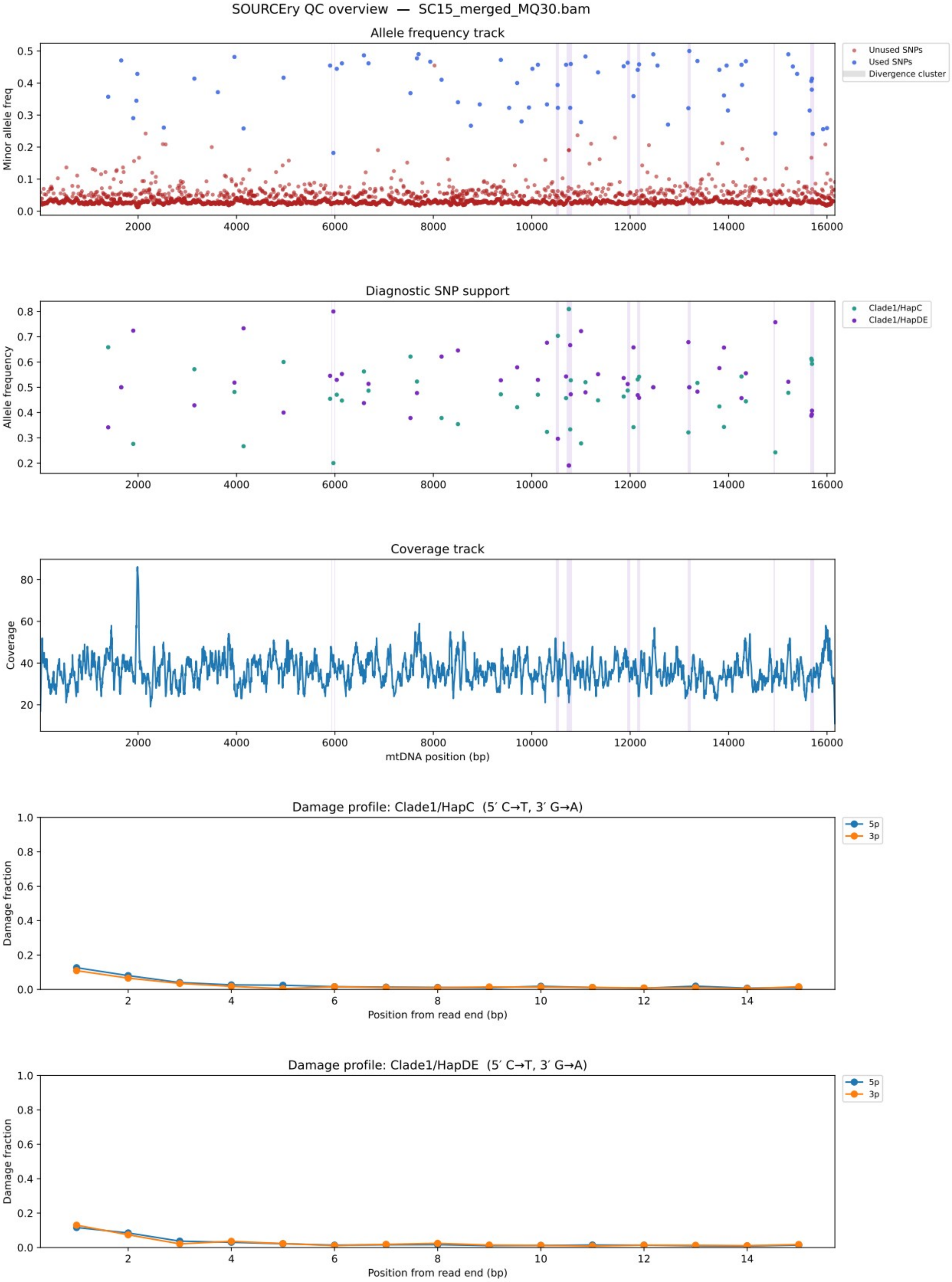

SOURCEry QC overview — SC15_merged_MQ30.bam
Allele frequency track
Minor allele freq
0.5
0.4
0.3
0.2
0.1
0.0
2000 4000 6000 8000 10000 12000 14000 16000
Unused SNPs
Used SNPs
Divergence cluster
Diagnostic SNP support
Allele frequency
0.8
0.7
0.6
0.5
0.4
0.3
0.2
2000 4000 6000 8000 10000 12000 14000 16000
Clade1/HapC
Clade1/HapDE
Coverage track
Coverage
80
60
40
20
2000 4000 6000 8000 10000 12000 14000 16000
mtDNA position (bp)
Damage profile: Clade1/HapC (5′ C→T, 3′ G→A)
Damage fraction
1.0
0.8
0.6
0.4
0.2
0.0
2 4 6 8 10 12 14
Position from read end (bp)
5p
3p
Damage profile: Clade1/HapDE (5′ C→T, 3′ G→A)
Damage fraction
1.0
0.8
0.6
0.4
0.2
0.0
2 4 6 8 10 12 14
Position from read end (bp)
5p
3p

**Fig. S4. SOURCEry QC overview for haplotype separation in SC15.**
Plots show minor allele frequencies across the mitogenome, allele frequencies at diagnostic SNPs supporting the inferred haplotype mixture ratio, sequencing coverage across the mitochondrial genome, and nucleotide misincorporation patterns characteristic of ancient DNA damage for each reconstructed haplotype. Grey shaded regions indicate locally divergent SNP clusters excluded from mixture ratio estimation. Allele frequency distributions show increased scatter compared to SC13, with diagnostic SNP frequencies forming partially overlapping bands centred around ~0.44 and ~0.56, consistent with the inferred mixture ratio of 0.44/0.56 for HapC and HapDE, respectively. The reduced separation between the two bands reflects both lower overall coverage and a mixture ratio closer to 0.5/0.5, which decreases statistical power to distinguish haplotypes and increases the influence of sampling variance on observed allele frequencies. Despite this reduced contrast, diagnostic SNP frequencies remain broadly consistent with the expected two-haplotype mixture model.

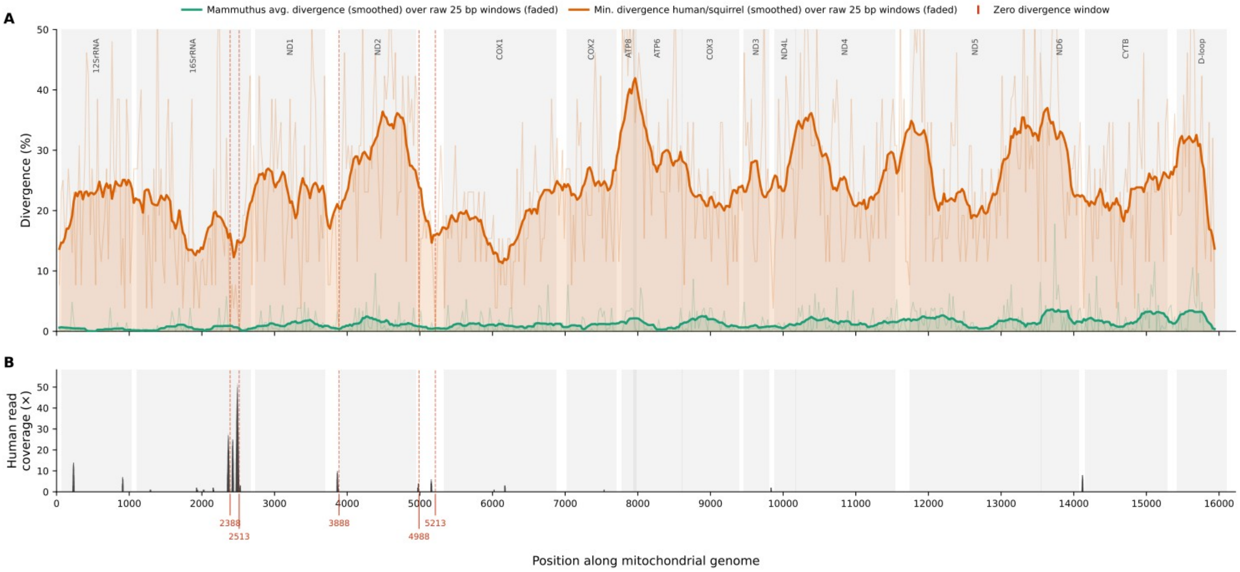


**Fig. S5. Pairwise divergence across the mammoth mitochondrial genome and genomic distribution of spuriously mapped simulated human mitochondrial reads.** (A) Pairwise divergence calculated in non-overlapping 25 bp windows. Teal: mean divergence across eight *Mammuthus* haplogroup representatives (Adycha, Clade 2/HapA, Chukochya, Clade 3/HapB1, Clade 3/HapB2, Clade 1/HapC, Clade 1/HapDE, Clade 1/HapF) relative to the Krestovka outgroup. Orange: minimum divergence observed across the three contaminant references — *Homo sapiens* (NC_012920), *Urocitellus richardsonii* (NC_031209), and *U. parryii* (NC_059785) — relative to Krestovka, representing the closest any contaminant genome comes to the reference in each window. Bold lines show uniform rolling means across 15 consecutive windows (~375 bp); faded traces show the raw 25 bp window values. Grey shading indicates annotated mitochondrial gene regions. (B) Per-base coverage of 177 simulated human mitochondrial reads spuriously mapping to the *trogontherii*-like mammoth mitochondrial reference (P045) following competitive mapping and zero-mismatch filtering with a minimum fragment length of 16 bp. All spuriously mapped reads had a mapping quality of 0. Red dashed lines indicate the five windows at which the minimum contaminant divergence reaches zero (positions ~2,389, ~2,514, ~3,889, ~4,989, and ~5,214 bp). Of the spuriously mapped reads, 75.7% overlapped intervals within 50 bp of these positions.

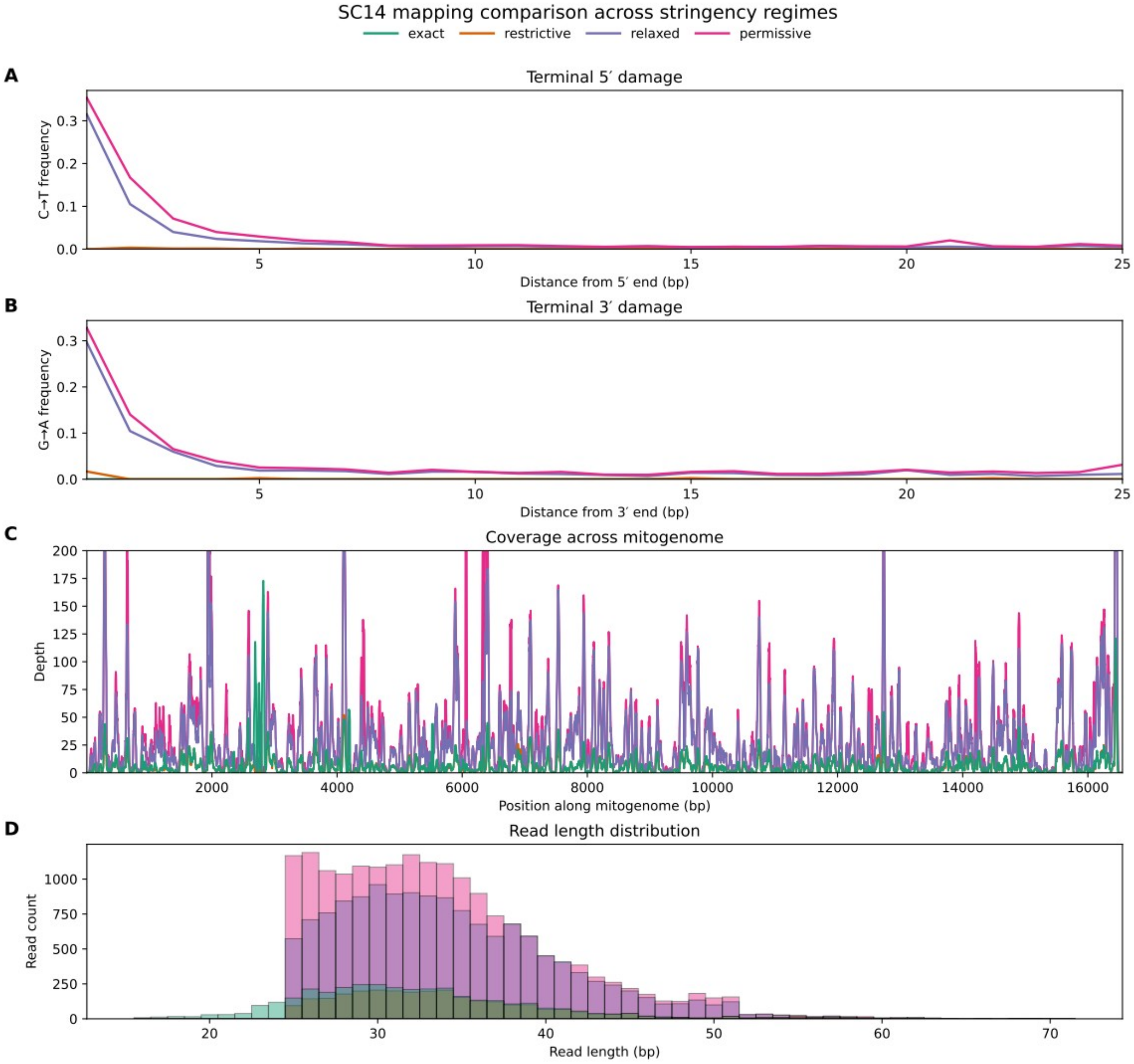


**Fig. S6. Comparison of mapping stringency regimes for SC14 mitochondrial genome reconstruction.**

Damage patterns, coverage, and fragment length distributions for reads mapped to the P045 reference using four progressively relaxed alignment strategies (exact, restrictive, relaxed, permissive). (A) Frequency of C→T substitutions relative to the reference at the 5′ ends of reads. (B) Frequency of G→A substitutions at the 3′ ends of reads. As expected, the exact mapping strategy shows no terminal mismatch patterns because only reads with zero mismatches to the reference were retained. (C) Coverage across the mitochondrial genome. Depth is capped at 200× for visualization to allow comparison among mapping strategies. (D) Distribution of read lengths for each mapping strategy. Colors correspond to mapping stringency regimes and are consistent with those used in the consensus support track figure.

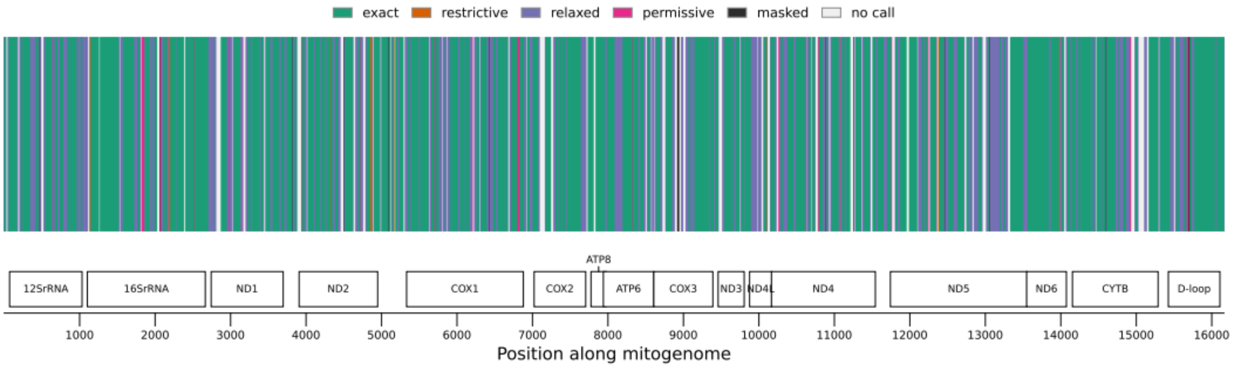


**Fig. S7. Final consensus support track for the reconstructed mitogenome of SC14.** Each position along the mitogenome (x-axis) is color-coded according to the mapping strategy that contributed the called base to the final consensus sequence. Strategies are applied in decreasing stringency: exact (teal), restrictive (orange), relaxed (purple), and permissive (pink). A base called by a stricter strategy takes precedence over all less stringent strategies at the same position. The exact strategy dominates the reconstruction, contributing bases at approximately 9,700 positions (~60% of the genome), indicating that the strictest mapping parameters were sufficient for the majority of the mitogenome. The relaxed strategy is the second largest contributor (~4,500 positions), while restrictive and permissive mappings each account for minor fractions (80 and 248 positions, respectively). Positions where all strategies returned an ambiguous base but at least one recovered a real base are shown as masked (dark charcoal); positions with no base call across any strategy are shown as no-call (light grey) and account for approximately 1,475 positions (~9%), concentrated in a small number of discrete regions likely reflecting low sequencing coverage or highly divergent sequence relative to the reference.

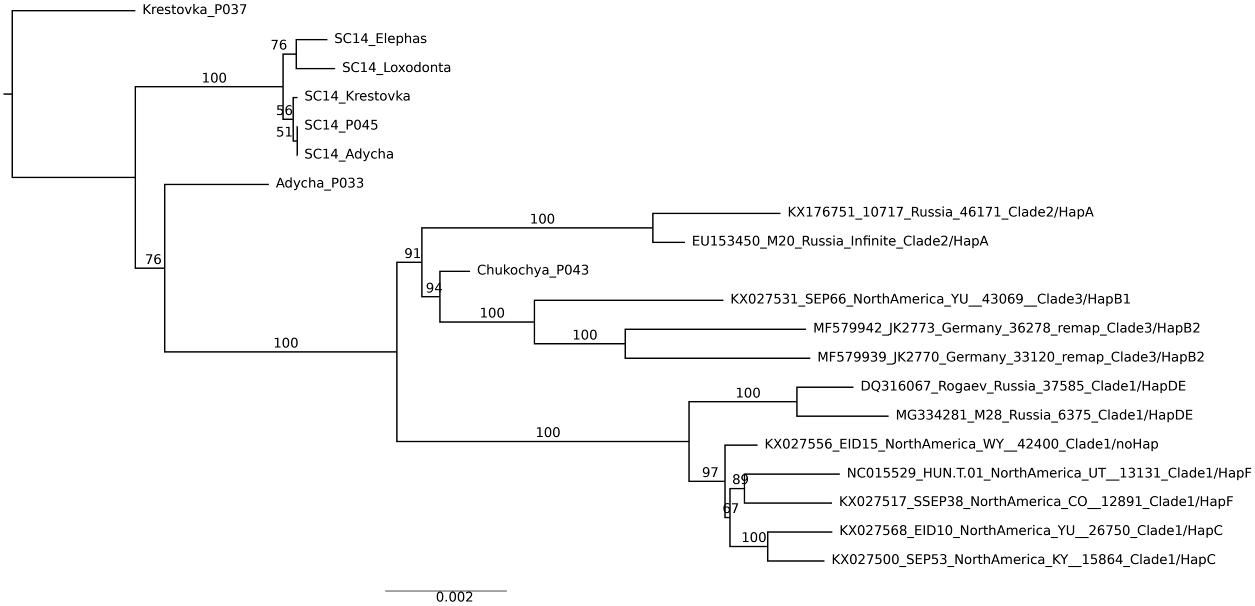


**Fig. S8. Reference-independence of SC14 mitogenome reconstruction.**
Phylogenetic tree showing consensus sequences reconstructed using alternative mapping references. Numbers at nodes indicate ultrafast bootstrap support values. The scale bar represents the expected number of substitutions per site.

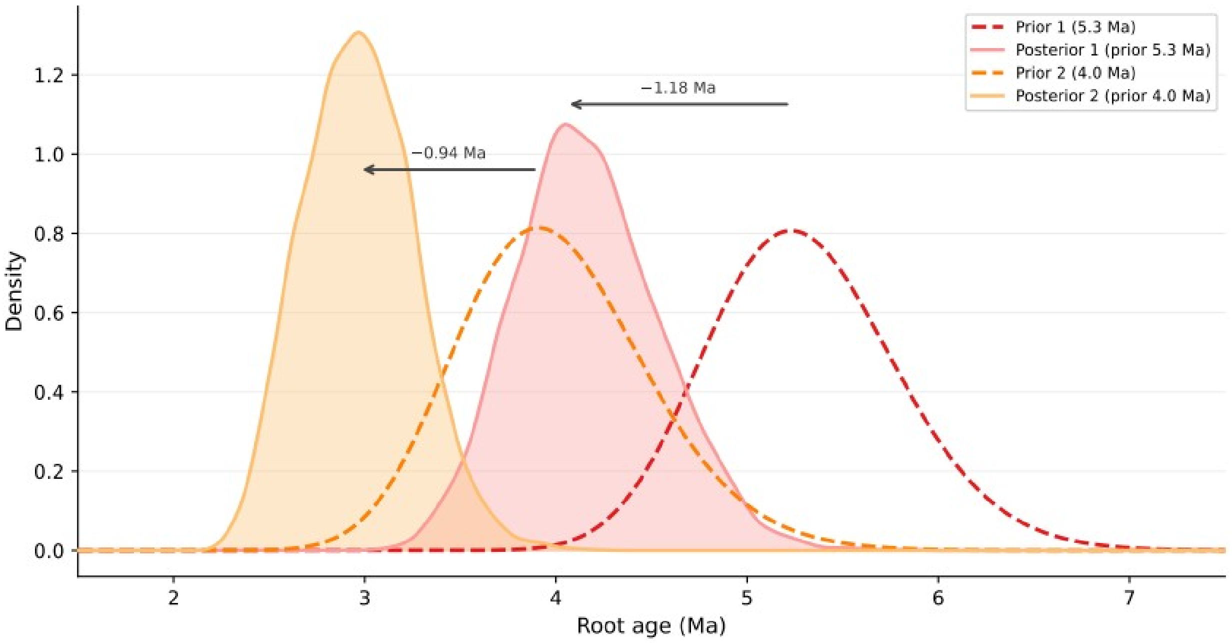


**Fig. S9. Sensitivity of the estimated root age to the lognormal prior on treeModel.rootHeight.** Dashed lines show the two lognormal priors applied (mean = 5.3 Ma and mean = 4.0 Ma; sd = 0.5 Ma in both cases). Filled curves show the corresponding marginal posterior densities estimated by BEAST (10% burn-in excluded). Arrows indicate the shift between prior mode and posterior mode for each analysis. In both runs the posterior is displaced substantially younger than the prior (−1.18 Ma and −0.94 Ma, respectively), suggesting that the sequence data contain a strong signal for a younger root age that is not fully accommodated by either prior.

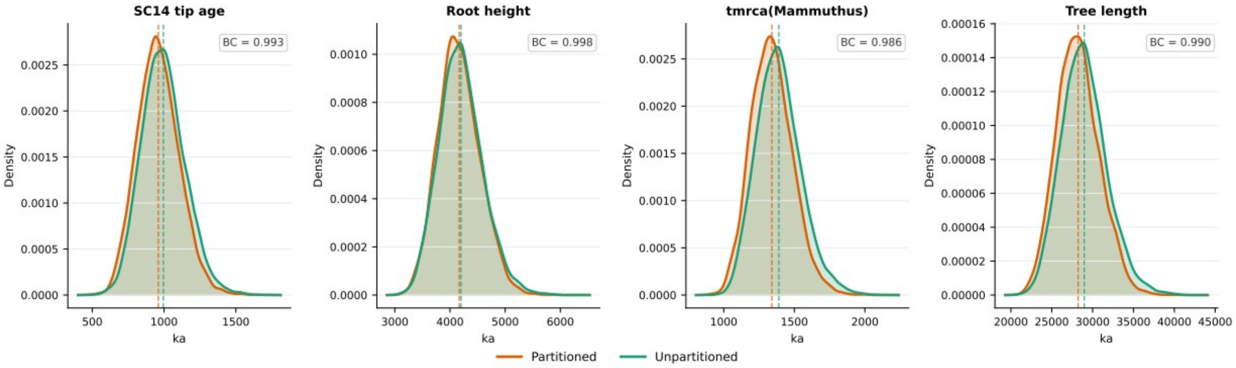


**Fig. S10. Comparison of posterior distributions for four key parameters estimated under partitioned and unpartitioned BEAST configurations** (strict clock, Skygrid coalescent, HKY+G+I substitution model; 10% burn in excluded; 100 million MCMC steps). Filled curves show kernel density estimates of the posterior; dashed vertical lines indicate posterior means. The Bhattacharyya coefficient (BC) quantifies distributional overlap, where a value of 1.0 indicates identical distributions. BC values ranging from 0.986 to 0.998 across all parameters demonstrate near-complete overlap between the two configurations, confirming that partitioning has no meaningful effect on any of the estimated quantities and justifying the use of the simpler unpartitioned model in all subsequent analyses.

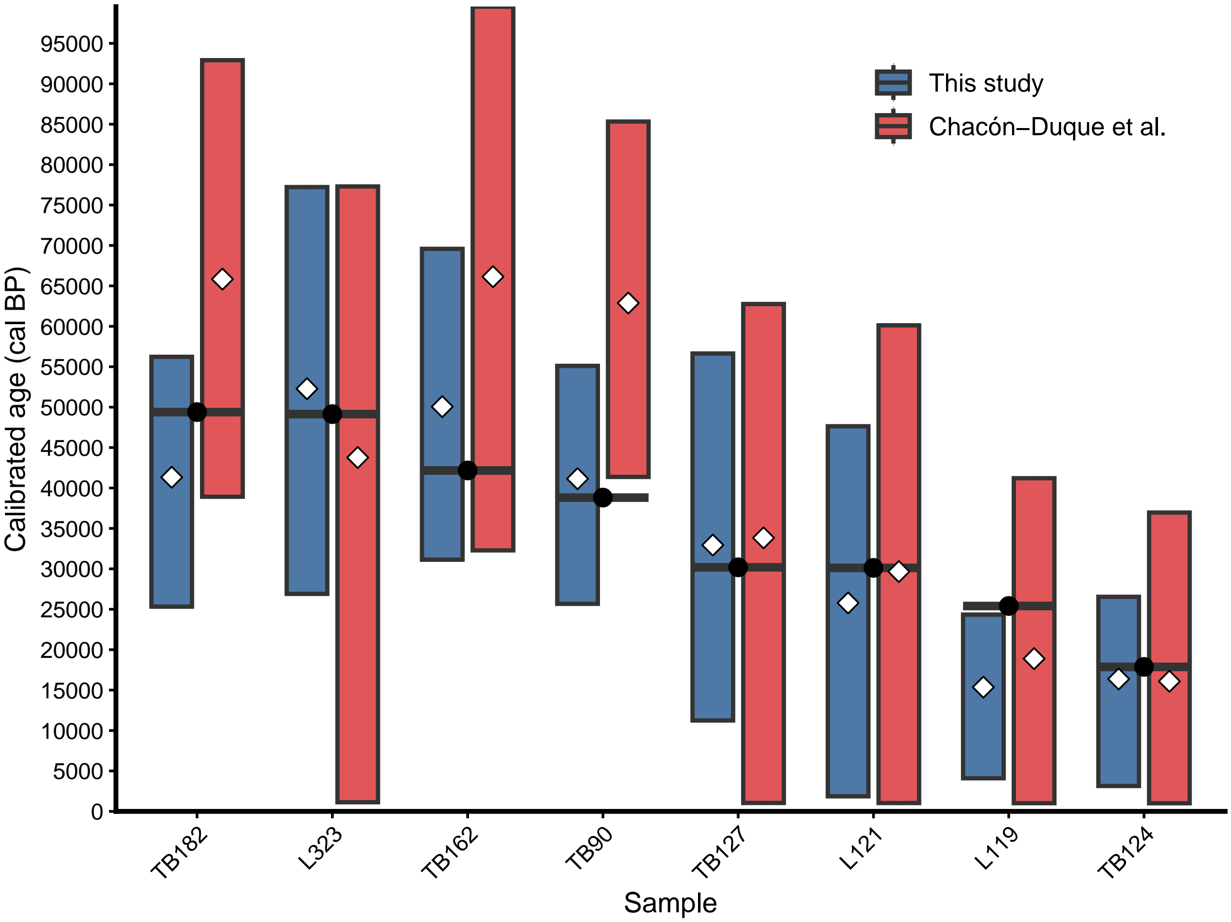


**Fig. S11. Molecular age estimates compared with radiocarbon constraints.**
Age estimates from our framework (blue) and Chacón-Duque et al. (red) for eight radiocarbon-dated mammoth mitogenomes. Black lines indicate calibrated radiocarbon ages; white diamonds show posterior mean estimates; colored bars show 95% HPD intervals.

**Data S1. (separate file)**

Table S1: Age estimates for 16 Middle Pleistocene Mammuthus mitochondrial genomes

Table S2: Sequencing and mapping statistics for mammoth mitochondrial DNA recovered from Late Pleistocene ground squirrel coprolites.

Table S3. Preprocessing statistics for sample SC14

Table S4. Mapping statistics for mammoth mitochondrial DNA recovered from Middle Pleistocene ground squirrel coprolites.

Table S5. List of all *Mammuthus* mitochondrial genomes included in phylogenetic analyses.

9. R. D. Guthrie, *Frozen Fauna of the Mammoth Steppe: The Story of Blue Babe* (University of Chicago Press, 1990).

10. G. D. Zazula, D. G. Froese, C. E. Schweger, R. W. Mathewes, A. B. Beaudoin, A. M. Telka, C. R. Harington, J. A. Westgate, Ice-age steppe vegetation in east Beringia. *Nature* **423**, 603–603 (2003).

11. T. J. Murchie, S. L. Cocker, S. Baleka, N. A. Vogel, L. Natola, E. Karpinski, D. Tirlea, M. A. Barrera, D. M. Grant, E. Morien, G. S. Long, L. Y. Rutledge, G. D. Zazula, B. J. Jensen, D. G. Froese, H. N. Poinar, Ground squirrel coprolites preserve complex archives of ancient environmental DNA over 700,000 years. *Nature Communications* (2026).

12. S. L. Cocker, G. D. Zazula, E. Hall, C. N. Jass, J. E. Storer, D. G. Froese, Predation, reoccupation, cannibalism, and scavenging? Records of small mammals in arctic ground

squirrel middens from east Beringia. *Arctic, Antarctic, and Alpine Research* **56**, 2428070 (2024).

18. Y. Wang, M. W. Pedersen, I. G. Alsos, B. De Sanctis, F. Racimo, A. Prohaska, E. Coissac, H. L. Owens, M. K. F. Merkel, A. Fernandez-Guerra, A. Rouillard, Y. Lammers, A. Alberti, F. Denoeud, D. Money, A. H. Ruter, H. McColl, N. K. Larsen, A. A. Cherezova, M. E. Edwards, G. B. Fedorov, J. Haile, L. Orlando, L. Vinner, T. S. Korneliussen, D. W. Beilman, A. A. Bjørk, J. Cao, C. Dockter, J. Esdale, G. Gusarova, K. K. Kjeldsen, J. Mangerud, J. T. Rasic, B. Skadhauge, J. I. Svendsen, A. Tikhonov, P. Wincker, Y. Xing, Y. Zhang, D. G. Froese, C. Rahbek, D. N. Bravo, P. B. Holden, N. R. Edwards, R. Durbin, D. J. Meltzer, K. H. Kjær, P. Möller, E. Willerslev, Late Quaternary dynamics of Arctic biota from ancient environmental genomics. *Nature* **600**, 86–92 (2021).

19. S. L. Cocker, D. Tirlea, E. Francis, S. Kuzmina, G. D. Zazula, D. G. Froese, Latest Pleistocene (17,500–13,500 cal yr BP) Arctic ground squirrel (Sciuridae: Urocitellus parryii) middens record late persistence of steppe-tundra in central Yukon Territory. *Quaternary Research*, 1–19 (2025).

20. E. Willerslev, J. Davison, M. Moora, M. Zobel, E. Coissac, M. E. Edwards, E. D. Lorenzen, M. Vestergård, G. Gussarova, J. Haile, J. Craine, L. Gielly, S. Boessenkool, L. S. Epp, P. B. Pearman, R. Cheddadi, D. Murray, K. A. Bråthen, N. Yoccoz, H. Binney, C. Cruaud, P. Wincker, T. Goslar, I. G. Alsos, E. Bellemain, A. K. Brysting, R. Elven, J. H. Sønstebø, J. Murton, A. Sher, M. Rasmussen, R. Rønn, T. Mourier, A. Cooper, J. Austin, P. Möller, D. Froese, G. Zazula, F. Pompanon, D. Rioux, V. Niderkorn, A. Tikhonov, G. Savvinov, R. G. Roberts, R. D. E. MacPhee, M. T. P. Gilbert, K. H. Kjær, L. Orlando, C. Brochmann, P.

Taberlet, Fifty thousand years of Arctic vegetation and megafaunal diet. *Nature* **506**, 47–51 (2014).

21. J. A. Westgate, S. J. Preece, D. G. Froese, A. M. Telka, J. E. Storer, N. J. G. Pearce, R. J. Enkin, L. E. Jackson, W. LeBarge, W. T. Perkins, Gold Run tephra: a Middle Pleistocene stratigraphic and paleoenvironmental marker across west-central Yukon Territory, Canada. *Canadian Journal of Earth Sciences* **46**, 465–478 (2009).

22. S. D. Buryak, A. V. Reyes, B. J. L. Jensen, J. H. F. L. Davies, J. A. Westgate, S. A. DuFrane, Y. Luo, D. G. Froese, D. G. Pearson, J. A. Benowitz, Laser-ablation ICP-MS zircon U-Pb ages for key Pliocene-Pleistocene tephra beds in unglaciated Yukon and Alaska. *Quaternary Geochronology* **73**, 101398 (2022).

23. D. G. Froese, J. A. Westgate, A. V. Reyes, R. J. Enkin, S. J. Preece, Ancient Permafrost and a Future, Warmer Arctic. *Science* **321**, 1648–1648 (2008).

24. J. Storer, A Middle Pleistocene (late Irvingtonian) Mammalian fauna from Thistle Creek, Klondike Goldfields Region of Yukon Territory, Canada. (2004).

25. L. Orlando, A. Ginolhac, G. Zhang, D. Froese, A. Albrechtsen, M. Stiller, M. Schubert, E. Cappellini, B. Petersen, I. Moltke, P. L. F. Johnson, M. Fumagalli, J. T. Vilstrup, M. Raghavan, T. S. Korneliussen, A.-S. Malaspinas, J. Vogt, D. Szklarczyk, C. D. Kelstrup, J. Vinther, A. Dolocan, J. Stenderup, A. M. V. Velazquez, J. A. Cahill, M. Rasmussen, X. Wang, J. Min, G. D. Zazula, A. Seguin-Orlando, C. Mortensen, K. Magnussen, J. F. Thompson, J. Weinstock, K. Gregersen, K. H. Roed, V. Eisenmann, C. J. Rubin, D. C. Miller, D. F. Antczak, M. F. Bertelsen, S. Brunak, K. A. S. Al-Rasheid, O. Ryder, L. Andersson, J. Mundy, A. Krogh, M. T. P. Gilbert, K. Kjaer, T. Sicheritz-Pontén, L. J. Jensen, J. V. Olsen, M. Hofreiter, R. Nielsen, B. Shapiro, J. Wang, E. Willerslev, Recalibrating Equus evolution using the genome sequence of an early Middle Pleistocene horse. *Nature* **499**, 74–78 (2013).

40. P. J. Reimer, W. E. N. Austin, E. Bard, A. Bayliss, P. G. Blackwell, C. B. Ramsey, M. Butzin, H. Cheng, R. L. Edwards, M. Friedrich, P. M. Grootes, T. P. Guilderson, I. Hajdas, T. J. Heaton, A. G. Hogg, K. A. Hughen, B. Kromer, S. W. Manning, R. Muscheler, J. G. Palmer, C. Pearson, J. van der Plicht, R. W. Reimer, D. A. Richards, E. M. Scott, J. R. Southon, C. S. M. Turney, L. Wacker, F. Adolphi, U. Büntgen, M. Capano, S. M. Fahrni, A. Fogtmann-Schulz, R. Friedrich, P. Köhler, S. Kudsk, F. Miyake, J. Olsen, F. Reinig, M. Sakamoto, A. Sookdeo, S. Talamo, The IntCal20 Northern Hemisphere Radiocarbon Age Calibration Curve (0–55 cal kBP). *Radiocarbon* **62**, 725–757 (2020).

47. H. B. Hansen, P. B. Damgaard, A. Margaryan, J. Stenderup, N. Lynnerup, E. Willerslev, M. E. Allentoft, M. Sikora, K.-G. Sjogren, S. Rasmussen, M. Rasmussen, W. Haak, I. Lazaridis, N. Patterson, N. Rohland, S. Mallick, B. Llamas, I. Mathieson, S. Roodenberg, M. Collins, D. Harker, J. Haile, C. Oskam, M. Hale, C. Der Sarkissian, M. C. Ávila-Arcos, R. Barnett, P. Campos, E. Cappellini, P. Damgaard, A. Margaryan, H. Schroeder, L. Orlando, R. Pinhasi, D. M. Fernandes, K. Sirak, M. Novak, S. Connell, S. Alpaslan-

Roodenberg, C. Gamba, E. R. Jones, M. Teasdale, R. L. McLaughlin, G. González-Fortes, V. Mattiangeli, C. J. Adler, D. Donlon, A. Cooper, G. Consortium, P. Korlević, T. Gerber, M.-T. Gansauge, M. Hajdinjak, S. Nagel, A. Ayinuer-Petri, K. Hanghøj, C. Gaunitz, A. H. Alfarhan, S. A. Alquraishi, K. Al-Rasheid, T. Frisch, M. Sørensen, S. Overgaard, M. Lind, P. Bretlau, M. Llorente, E. Jones, A. Eriksson, V. Siska, K. W. Arthur, J. W. Arthur, D. Nadel, G. Rollefson, D. Merrett, P. Skoglund, C. Posth, M. J. T. Spriggs, F. Valentin, S. Bedford, N. Jeffery, F. Spoor, L. Harvig, K. Frei, T. Price, M. Jørkov, J. Heinemeier, A. Norén, A. Czarnetzki, M. Graw, P. Homøe, L. Skovgaard, N. Rasmussen, G. Scott, C. Turner, M. Powell, S. Molnar, L. Manzanilla, W. Middleton, J. Burton, R. Bentley, C. Warinner, J. Rodrigues, R. Vyas, C. Trachsel, N. Shved, J. Grossmann, C. Smith, A. Chamberlain, M. Riley, C. B. Stringer, M. Collins, M. T. P. Gilbert, H. Bandelt, M. Hofreiter, I. M. Barnes, A. Ginolhac, G. Zhang, D. Froese, A. Albrechtsen, M. Stiller, M. Meyer, M. Kircher, S. Lindgreen, M. Martin, H. Li, R. Durbin, H. Jónsson, M. Schubert, P. H. Johnson, B. E. Deagle, J. Eveson, S. Jarman, Q. Fu, P. Moorjani, F. Jay, S. M. Slepchenko, A. Bondarev, T. S. Korneliussen, R. Nielsen, A. W. Briggs, U. Stenzel, P. L. F. Johnson, R. E. Green, J. Kelso, K. Prüfer, J. Krause, S. Pääbo, J. Pedersen, E. Valen, A. M. V. Velazquez, B. Parker, X. Guo, Y. Wang, K. E. Lohmueller, Y. Li, I. Moltke, L. P. Tomsho, S. Rendulic, M. Packard, D. Drautz, A. Sher, U. Mannering, K. Kristiansen, A. S. Wilson, I. Skals, D. Higgins, A. B. Rohrlach, J. Kaidonis, G. Townsend, J. J. Austin, Comparing Ancient DNA Preservation in Petrous Bone and Tooth Cementum. *Plos One* **12**, e0170940 (2017).

62. D. Benson, M. Cavanaugh, K. Clark, I. Karsch-Mizrachi, D. Lipman, J. Ostell, E. Sayers, GenBank Nucleic Acids Research 41 (D1): D36–D42. (2013).

82. K. H. Kjær, M. Winther Pedersen, B. De Sanctis, B. De Cahsan, T. S. Korneliussen, C. S. Michelsen, K. K. Sand, S. Jelavić, A. H. Ruter, A. M. A. Schmidt, K. K. Kjeldsen, A. S. Tesakov, I. Snowball, J. C. Gosse, I. G. Alsos, Y. Wang, C. Dockter, M. Rasmussen, M. E. Jørgensen, B. Skadhauge, A. Prohaska, J. Kristensen, M. Bjerager, M. E. Allentoft, E. Coissac, I. G. Alsos, E. Coissac, A. Rouillard, A. Simakova, A. Fernandez-Guerra, C. Bowler, M. Macias-Fauria, L. Vinner, J. J. Welch, A. J. Hidy, M. Sikora, M. J. Collins, R. Durbin, N. K. Larsen, E. Willerslev, A 2-million-year-old ecosystem in Greenland uncovered by environmental DNA. *Nature* **612**, 283–291 (2022).

83. C. Camacho, G. Coulouris, V. Avagyan, N. Ma, J. Papadopoulos, K. Bealer, T. L. Madden, BLAST+: architecture and applications. *BMC Bioinformatics* **10**, 421 (2009).

84. B. Langmead, C. Wilks, V. Antonescu, R. Charles, Scaling read aligners to hundreds of threads on general-purpose processors. *Bioinformatics* **35**, 421–432 (2019).

85. K. Clark, I. Karsch-Mizrachi, D. J. Lipman, J. Ostell, E. W. Sayers, GenBank. *Nucleic Acids Res* **44**, D67–D72 (2016).

86. N. A. O’Leary, M. W. Wright, J. R. Brister, S. Ciufo, D. Haddad, R. McVeigh, B. Rajput, B. Robbertse, B. Smith-White, D. Ako-Adjei, A. Astashyn, A. Badretdin, Y. Bao, O. Blinkova, V. Brover, V. Chetvernin, J. Choi, E. Cox, O. Ermolaeva, C. M. Farrell, T. Goldfarb, T. Gupta, D. Haft, E. Hatcher, W. Hlavina, V. S. Joardar, V. K. Kodali, W. Li, D. Maglott, P. Masterson, K. M. McGarvey, M. R. Murphy, K. O’Neill, S. Pujar, S. H. Rangwala, D. Rausch, L. D. Riddick, C. Schoch, A. Shkeda, S. S. Storz, H. Sun, F. Thibaud-Nissen, I. Tolstoy, R. E. Tully, A. R. Vatsan, C. Wallin, D. Webb, W. Wu, M. J. Landrum, A. Kimchi, T. Tatusova, M. DiCuccio, P. Kitts, T. D. Murphy, K. D. Pruitt, Reference sequence (RefSeq) database at NCBI: current status, taxonomic expansion, and functional annotation. *Nucleic Acids Res* **44**, D733–D745 (2016).

92. S. Baleka, H. N. Poinar, SOURCEry: read-level separation of mixed mitochondrial haplotypes in ancient sedimentary DNA. bioRxiv [Preprint] (2026).
